# Cell type-specific optogenetic ground truth for the LFP aperiodic exponent as a marker of cortical inhibition

**DOI:** 10.64898/2026.12.01.770564

**Authors:** Mostafa Abdollahi Sarvi, Alireza Sardaripour

## Abstract

The aperiodic (1/f) exponent of field potentials is widely used as a noninvasive readout of cortical excitation–inhibition balance, but it has not been tested against cell type-specific causal manipulations. We used optogenetic activation of parvalbumin (PV), somatostatin (SST) and vasoactive intestinal peptide (VIP) interneurons during Neuropixel recordings in the mouse visual cortex as ground truth. In a discovery cohort (53 mice), VIP activation, which disinhibits pyramidal cells, flattened the exponent in all cortical layers; PV activation steepened it in the gamma band; and SST activation steepened it selectively in cortical layer 4. Both preregistered predictions replicated in an independent cohort of 54 mice (VIP, −0.16 versus −0.16; SST layer 4 signature, +0.16 versus +0.17), and neither was explained by spike-waveform contamination. Exploratory analyses revealed that a strong SST drive instead flattened the spectrum outside layer 4 and evoked a transient ∼90-Hz oscillation. Forward modelling showed why: in a measurement model the sign of a given synaptic change depended on the fitting method, and the VIP fingerprint was not that of a static excitation–inhibition conductance shift; a spiking circuit constrained only by measured firing reproduced the VIP flattening and the intensity-dependent SST reversal as loss and gain of slow dendritic inhibition, but not the PV effect. In a natural Vip-up, Sst-down state (stimulus omissions; preregistered, 54 mice), the exponent flattened by only −0.017, whereas broadband high-frequency power tracked summed excitatory firing. The exponent tracks the inhibitory circuit state but, in a band-, layer- and intensity-dependent manner.

## Introduction

Neural field potentials, from scalp EEG to intracortical local field potentials (LFPs), share a common spectral shape: beneath any oscillatory peak, power falls with a frequency of approximately 1/fᵡ, a power law whose exponent χ sets the steepness of the decline [1,2]. Once treated as background noise, this aperiodic component becomes a signal on its own right. Its exponent changes with arousal and anesthesia, sleep stage, aging, attention and sensory statistics and differs across neurodevelopmental, psychiatric and neurological disorders [3–6]. Because it can be measured from any electrophysiological recording, including clinical EEG and intraoperative electrocorticography, it is attractive as a scalable biomarker.

The most influential interpretation links the exponent to the balance between synaptic excitation and inhibition (E–I). In biophysical models, inhibitory (GABAergic) currents decay more slowly than excitatory (AMPA-mediated) currents do; thus, a shift toward inhibition concentrates power at low frequencies and steepens the spectrum, whereas a shift toward excitation flattens it [7]. Methods that separate aperiodic power from periodic power, such as spectral parameterization [8] and irregular-resampling auto spectral analysis (IRASA) [9], have made the exponent easy to estimate, and it is now among the most widely used noninvasive proxies of E–I balance. At the same time, methodological work has shown that the fitted exponent depends on the frequency range, oscillatory peaks that overlap the fit, and curvature (a “knee”) in the spectrum [8,10]. What the exponent reads in a given recording is therefore an empirical question.

The causal evidence behind the E–I interpretation is thin. These effects are derived mainly from pharmacology, such as the use of GABA-A receptor agonists and anesthetics, and from correlations with behavior, development or disease [4,7,11]. These manipulations act on all inhibitory synapses at once and change the state of the brain globally. Cortical inhibition, however, does not occur in a single quantity. Parvalbumin (PV) interneurons inhibit the perisomatic region of pyramidal cells and pace gamma rhythms [12–14]. Somatostatin (SST) interneurons inhibit distal dendrites and shape surround suppression and visually induce gamma [15,16]. Vasoactive intestinal peptide (VIP) interneurons inhibit mainly SST cells and thereby disinhibit pyramidal neurons [17–20]. If the exponent is inhibited, the activated PV or SST cells should steepen it, and the activated VIP cells should flatten it. Because these classes act in different compartments and layers, the exponent should also carry laminar signatures that a cortex-wide or scalp average may hide.

Two further problems complicate any test. First, above approximately 50 Hz, the LFP contains waveforms of nearby action potentials, so manipulations that change firing can change the high-frequency spectrum without any change in synaptic current [21–23]. Second, field potentials summed across cortical layers mix sources with different, and possibly opposing, responses [2,24,25]. A convincing test therefore needs cell type-specific manipulations, explicit removal of spike contamination, laminar resolution and, ideally, replication in independent animals.

The Allen Brain Observatory Neuropixels datasets make such a test possible at scale [26]. Every session ends with an optogenetic block in which channelrhodopsin-2 (ChR2) is expressed in PV, SST or VIP interneurons, or not at all, and the same light ramp is delivered while hundreds of channels record LFP and single units across the visual cortex [27,28]. We used this block as a cell type-specific ground truth, controlled for the visual and thermal effects of light with wild-type mice, removed spike-waveform contamination explicitly, and assigned cortical layers from the current source density (CSD). We then tested the two main discovery findings as preregistered hypotheses in an independent cohort and another dataset, the Allen Visual Behavior Neuropixels dataset [29]. VIP activation flattened the exponent, and SST activation left a layer 4-specific signature in both cohorts, whereas the size and sign of the SST effects outside layer 4 depended on light intensity.

## Results

### A cell type-resolved causal test of the aperiodic exponent

We analyzed the optogenetic block that ended every session of the Allen Visual Coding Neuropixels dataset (Fig. 1a–c; Table 1). Mice expressed ChR2 in PV (Pvalb-IRES-Cre; Ai32), SST (Sst-IRES-Cre;Ai32) or VIP (Vip-IRES-Cre;Ai32) interneurons or were wild type. Each trial involved a 1-s raised-cosine light ramp at three intensities. We compared LFP power in a light window (0.2–0.8 s after onset) with a prelight baseline (−0.7 to −0.1 s) on every channel. The aperiodic exponent and offset were estimated with spectral parameterization [8] over 30–150 Hz after the line-noise bands were interpolated (Fig. 1d,e). The primary outcome, fixed before the full analysis, was the light-induced change in exponent (Δχ) at the highest intensity, which was averaged over visual-cortex channels (VISp) and the higher visual areas (VISl, VISal, VISrl, VISam, VISpm and smaller areas; any CCF acronym beginning with ‘VIS’) and compared between each Cre line and wild-type mouse at the level of the mice. The wild-type contrast removes the visual and thermal effects of the light itself, which alone flats the spectrum (Δχ = −0.09, P = 3 × 10⁻⁶, n = 26 mice).

**Figure 1:**
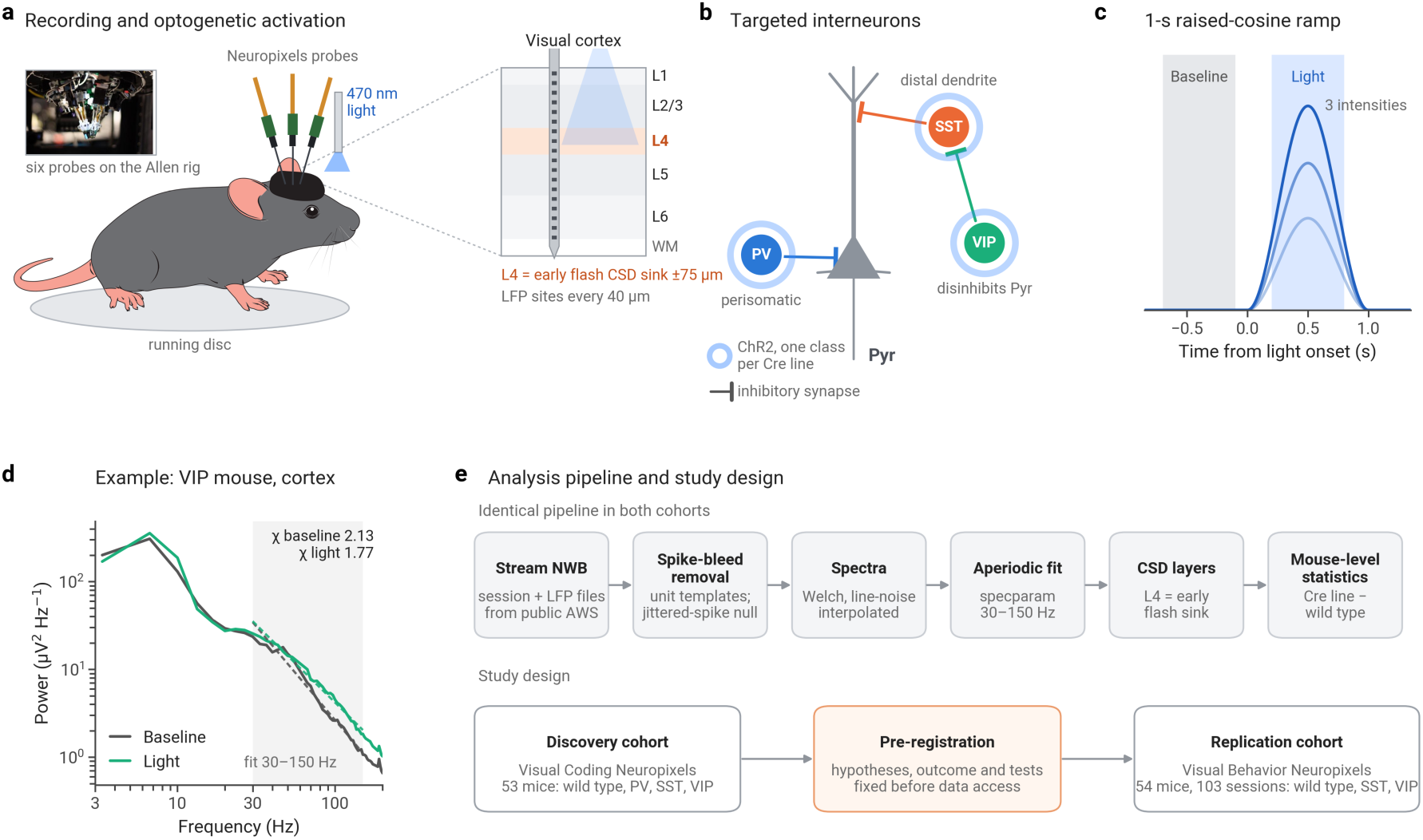
Cell type-resolved causal test of the aperiodic exponent. **a**, recording configuration: head-fixed mouse on a running disc, Neuropixels probes through the visual cortex into the thalamus and hippocampus, and blue light delivered above the visual cortex. **b**, Simplified cortical circuit. PV cells inhibit pyramidal (Pyr) somata, SST cells inhibit distal dendrites, and VIP cells inhibit SST cells, disinhibiting Pyr. ChR2 was expressed in one interneuron class per Cre line. **c**, Light protocol: 1-s raised-cosine ramp at three intensities, with baseline and light analysis windows. **d**, Example cortical LFP spectra (VIP mouse, mean over cortical channels) at baseline and during light, with least-squares fits over 30–150 Hz (dashed); χ is the negative slope in log–log coordinates. This mouse’s Δχ (−0.24) is close to the VIP group mean. **e**, Analysis pipeline, from streamed NWB files to mouse-level statistics, and preregistered replication. The mouse drawing in **a** is adapted from SciDraw (A. Hardaway, “C57BL6 Mouse with headcap and fibers”, doi:10.5281/zenodo.6875579, CC BY 4.0; implanted fibres removed, probes and light added). The inset photograph of six Neuropixels probes on the recording rig is reproduced from the Allen Brain Observatory Visual Behavior Neuropixels Technical White Paper (Allen Institute for Brain Science, v1.0, 2022, Fig. 3).

**Table 1:** Cohorts and samples.

|  | Discovery: Visual Coding Neuropixels | Replication: Visual Behavior Neuropixels |
|---|---|---|
| Task | Passive viewing | Active image-change detection, then passive replay |
| Sessions analyzed | 53 (one per mouse) | 103 (two per mouse) |
| Wild type (mice) | 26 | 20 |
| PV-Cre;Ai32 (mice) | 7 | — (no PV line) |
| SST-Cre;Ai32 (mice) | 12 | 23 |
| VIP-Cre;Ai32 (mice) | 8 | 11 |
| LFP sampling rate | 1,250 Hz | 2,500 Hz |
| Light source | LED or laser | Laser |
| Probes covering the optogenetic block | 301/309 | 580/609 |
| Probes with a plausible CSD layer 4 | 193/301 | 331/580 |
| Exclusions | 4 wild-type sessions without optogenetic block; 1 PV session without LFP | Sessions flagged abnormal (AllenSDK default) |
| Role | Hypothesis generation | Preregistered confirmatory test |

The manipulations worked as intended. Short-latency light responses identified ChR2-expressing units in each Cre line, and regular-spiking (putative pyramidal) firing during the ramp fell with PV (−0.99 log₂ units relative to wild type) and SST activation (−1.13) and rose with VIP activation (+0.21) (Extended Data Fig. 1). The spectral fits were good: R² ≥ 0.8 on 99% of the channels, and 301 of 309 probes covered the optogenetic block.

### VIP activation flattens the exponent, whereas PV activation steepens it in the gamma band

VIP activation flattened the cortical spectrum relative to that of the wild type (Δχ difference −0.16 [−0.29, −0.01], Holm-corrected P = 0.013; 8 versus 26 mice; Fig. 2a). The effect increased with light intensity, was greater at higher frequencies (40–90 Hz, −0.25; 60–150 Hz, −0.33; Fig. 2b), and had the same sign with every estimator (log–log regression and IRASA [9]; the IRASA interval narrowly included zero), in mixed-effects models and after excluding channels with large light-evoked deflections (Extended Data Fig. 2). The frequency-resolved spectra revealed a broadband gain in high-frequency power, as expected if disinhibited pyramidal cells shift the balance of synaptic currents toward excitation (Fig. 2c).

**Figure 2:**
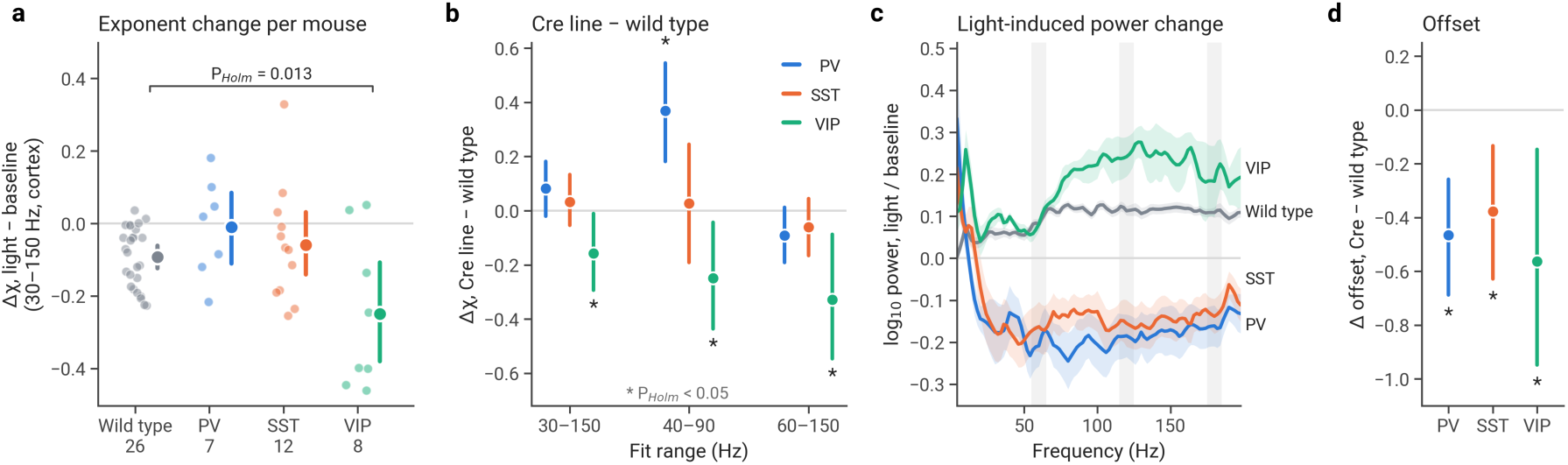
VIP activation flattens, and PV activation steepens the cortical aperiodic exponent (discovery cohort). **a**, Light-induced change in exponent (Δχ, bleed-cleaned, 30–150 Hz) for each mouse; large symbols, mean ± 95% bootstrap CI. **b**, Genotype minus wild-type bleed-corrected Δχ for three fit ranges (mean ± 95% CI; * Holm-corrected P < 0.05). **c**, Frequency-resolved light-induced change in power (log₁₀ light/baseline; uncleaned spectra), cortex, highest intensity; shading, s.e.m. across mice; gray bands, interpolated line-to-noise ranges. **d**, Change in aperiodic offset (60–150 Hz). Wild type n = 26, PV n = 7, SST n = 12, VIP n = 8 mice. Permutation tests, Holm-corrected across genotypes.

PV activation had the opposite sign but a narrower spectral footprint. In the gamma band, the spectrum strongly steepened (40–90 Hz: +0.37 [+0.19, +0.55], P = 0.0004; 7 versus 26 mice), whereas over the primary 30–150 Hz range, the effect was smaller and not significant after spike-bleed removal (+0.08 [−0.02, +0.18]; Fig. 2a, b). In PV mice, steepening was statistically explained by reduced firing. SST activation, despite producing the strongest suppression of pyramidal firing, left the cortex-wide exponent unchanged (+0.03 [−0.06, +0.13], P = 0.43). All three Cre lines lowered the aperiodic offset (Fig. 2d); in PV and SST mice this reflected a broadband loss of power (Fig. 2c), whereas in VIP mice it largely reflects the rotation of a flatter spectrum.

### Spike waveform bleed contributes to, but does not explain, the effects

Action potentials of nearby neurons leak into the LFP above approximately 50 Hz [21–23], and optogenetic manipulations change firing. We therefore estimated, for every sorted unit, its spike-triggered LFP waveform on each channel within 120 µm and subtracted these templates inside the analysis windows (Fig. 3a). A matched null applied the same procedure with spike times jittered by 20–100 ms. In synthetic data with known contamination, the method removed 95–97% of the planted spike-waveform power and cut the error in Δχ by 77–90%; it left uncontaminated data unchanged and removed nothing when spike times were jittered (Extended Data Fig. 3).

**Figure 3:**
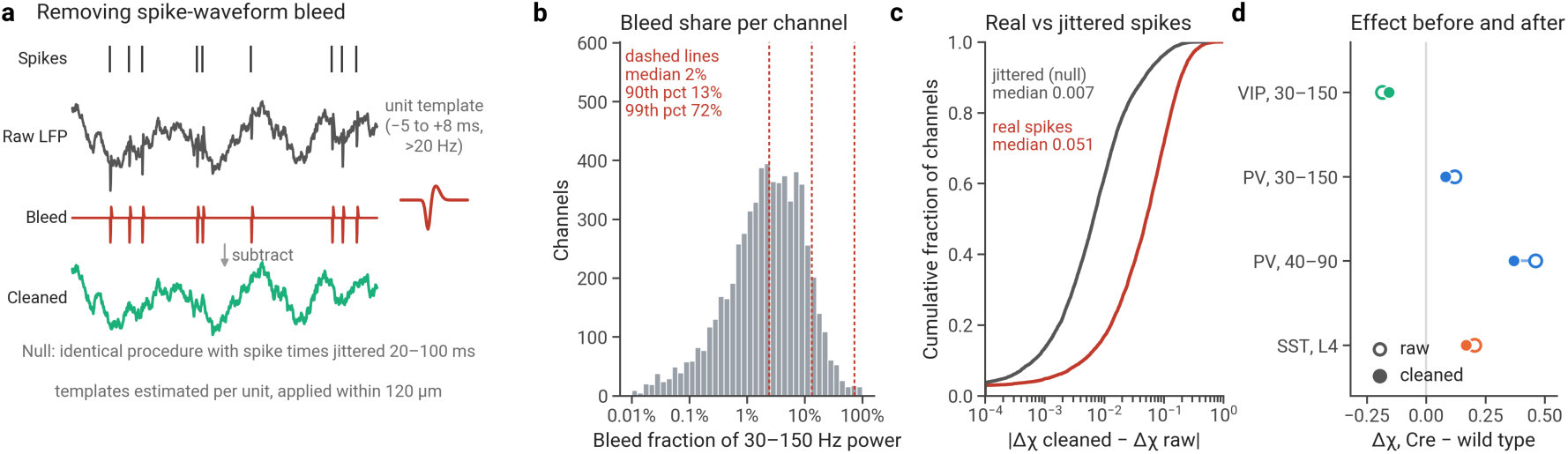
Spike waveform bleeding contributes to, but does not explain, the effects. **a**, Bleed removal: for each unit, spike-triggered LFP templates on nearby channels are convolved with its spike train and subtracted inside the analysis windows; a jittered-spike null repeats the procedure with misaligned spikes. **b**, Distribution across channels of the bleed fraction of 30–150 Hz power during light; dashed lines, median, 90th and 99th percentiles (275 channels with no nearby unit are not shown). **c**, Absolute change in Δχ produced by cleaning with real versus jittered spike times. **d**, Genotype minus wild-type effects before (open) and after (filled) bleeding removal.

In real recordings, the estimated bleed made up a median of 2% of the 30–150 Hz power, but it exceeded 11% on one in ten channels and reached 72% on the worst 1% during light (Fig. 3b). Removing it changed exponents approximately eight times more than the jittered null (median absolute change 0.050 versus 0.007; Fig. 3c), and the null reproduced the uncleaned results exactly. Bleed removal decreased the PV effect at 30–150 Hz by approximately one-third (+0.12 to +0.08) but left the VIP effect (−0.18 to −0.16) and the SST layer effect (below) essentially unchanged (Fig. 3d). All the results below use the bleed-cleaned exponent.

### SST activation acts on the exponent in layer 4

The absence of a cortex-wide SST effect could hide opposing laminar effects. We assigned layers on each probe from the flash-evoked CSD [24,25], taking layer 4 as the strongest early (25–75 ms) current sink ± 75 µm (Fig. 4a). A plausible layer 4 was found on 193 of 301 probes (87% in V1), at a median relative depth of 0.41 (Extended Data Fig. 4).

**Figure 4:**
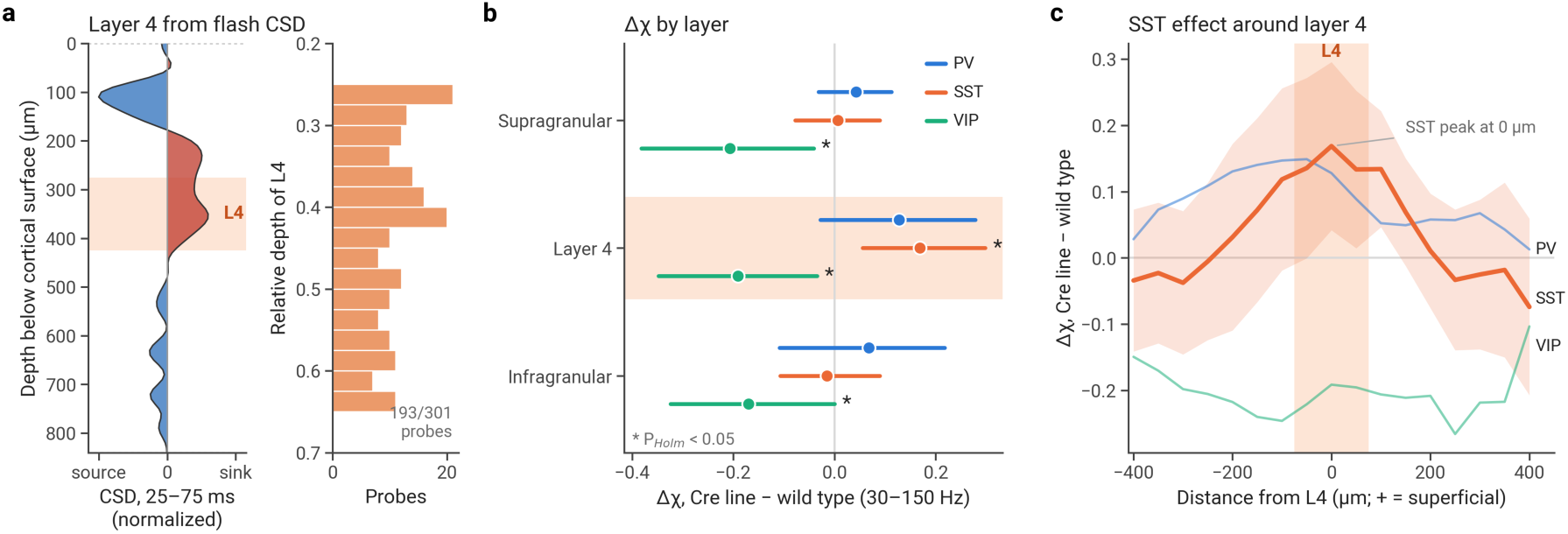
SST activation acts on the exponent in CSD-defined layer 4. **a**, Layer assignment: example flash-evoked CSD depth profile, 25–75 ms (smoothed for display, σ = 25 µm), with the layer 4 sink marked (left) and the relative depth of layer 4 across probes (right). **b**, Genotype minus wild-type Δχ in the supragranular, layer 4 and infragranular channels (mean ± 95% CI). **c**, SST minus wild-type Δχ as a function of distance from layer 4 (150-µm sliding window; shading, 95% CI). The PV and VIP are shown as thin lines for comparison; orange band, layer 4.

SST activation steepened the exponent in layer 4 (+0.17 versus wild type, Holm-corrected P = 0.014) but not in the supra- or infragranular layers (Fig. 4b). An independent depth estimate yielded the same result (+0.23 in the middle depth bin). Within the mice, the difference in the number of layer 4 minus other layers was greater in the SST than in the wild-type mice (+0.17 [+0.11, +0.23], P < 0.0001). Sliding a 150-µm window across the column, the SST effect peaked exactly at CSD-defined layer 4 (ranking 1 of 17 positions) and fell to zero above ±200 µm (Fig. 4c). In contrast, VIP flattening was present in every layer, and PV steepening showed only a weak layer 4 bias (+0.06, P = 0.09; Fig. 4b).

All three discovery effects pointed in the same direction in the two independent halves of the cohort (brain observatory and functional connectivity mice), and no single mouse reversed any of them (leave-one-out ranges: VIP −0.20 to −0.13; PV 40–90 Hz +0.32 to +0.43; SST layer 4 +0.12 to +0.19; Extended Data Fig. 5).

### Preregistered replication in an independent cohort

Before accessing any data, we registered two directional hypotheses, the outcome, the tests and the exclusion rules for replication in the Allen Visual Behavior Neuropixels dataset [29] (Methods; Table 2). This cohort differed in task (active image-change detection), recording rig, LFP sampling rate (2,500 Hz) and light intensities and included SST and VIP but not PV mice. The full discovery pipeline was applied unchanged to 103 sessions from 54 mice (20 wild type, 23 SST, 11 VIP); the two sessions of each mouse were averaged.

**Table 2:** Preregistered hypotheses and outcomes. Outcome: bleed-cleaned Δχ (30–150 Hz, highest intensity, visual cortex), mouse means; one-sided permutation tests, α = 0.05 each.

| Hypothesis | Contrast | Discovery estimate [95% CI] | Replication estimate [95% CI] | Mice | One-sided P | Hedges g | Verdict |
|---|---|---|---|---|---|---|---|
| H1: VIP disinhibition flattens the spectrum | VIP − wild type, cortex | −0.158 [−0.293, −0.011] | −0.164 [−0.237, −0.094] | 11 vs 20 | < 0.0001 | −1.95 | Replicated |
| H2: SST acts in layer 4 | SST − wild type, L4 minus other layers | +0.169 [+0.108, +0.234] | +0.163 [+0.119, +0.207] | 23 vs 20 | < 0.0001 | 2.05 | Replicated |
| H2b (secondary): SST steepens layer 4 | SST − wild type, within L4 | +0.169 [+0.057, +0.298] | −0.046 [−0.118, +0.020] | 23 vs 20 | 0.88 | −0.37 | Not replicated |
| H1, 40–90 Hz (secondary) | VIP − wild type | −0.249 [−0.435, −0.043] | −0.181 [−0.264, −0.094] | 11 vs 20 | 0.0002 | −1.64 | Replicated |
| H1, 60–150 Hz (secondary) | VIP − wild type | −0.328 [−0.538, −0.094] | −0.402 [−0.523, −0.274] | 11 vs 20 | < 0.0001 | −2.81 | Replicated |
| H1, familiar sessions only | VIP − wild type | — | −0.155 [−0.227, −0.087] | 11 vs 18 | < 0.0001 | −1.80 | Replicated |
| H1, novel sessions only | VIP − wild type | — | −0.166 [−0.252, −0.082] | 11 vs 20 | 0.0001 | −1.73 | Replicated |
| H2, familiar sessions only | SST − wild type, L4 minus rest | — | +0.163 [+0.109, +0.216] | 22 vs 18 | < 0.0001 | 1.71 | Replicated |
| H2, novel sessions only | SST − wild type, L4 minus rest | — | +0.168 [+0.103, +0.231] | 21 vs 20 | < 0.0001 | 1.49 | Replicated |

Both hypotheses replicated with effect sizes almost identical to the discovery estimates (Fig. 5a–c). H1: VIP activation flattened the cortical exponent relative to that of the wild type (−0.164 [−0.237, −0.094], one-sided P < 0.0001, Hedges g = −1.95; discovery −0.158). H2: The within-mouse layer 4 minus other layers difference was greater in SST than in wild-type mice (+0.163 [+0.119, +0.207], P < 0.0001, g = 2.05; discovery +0.169). Each hypothesis was replicated separately in the first (familiar-image) and second (novel-image) sessions, which provided two further independent tests (Fig. 5d). No single mouse changed either conclusion, and the VIP effect held at 40–90 and 60–150 Hz, with and without bleed removal (Extended Data Fig. 6). The light-induced change in the exponent was stable within the mice across their two sessions (Spearman ρ = 0.80, P = 7 × 10⁻¹², n = 49; Fig. 5e).

**Figure 5:**
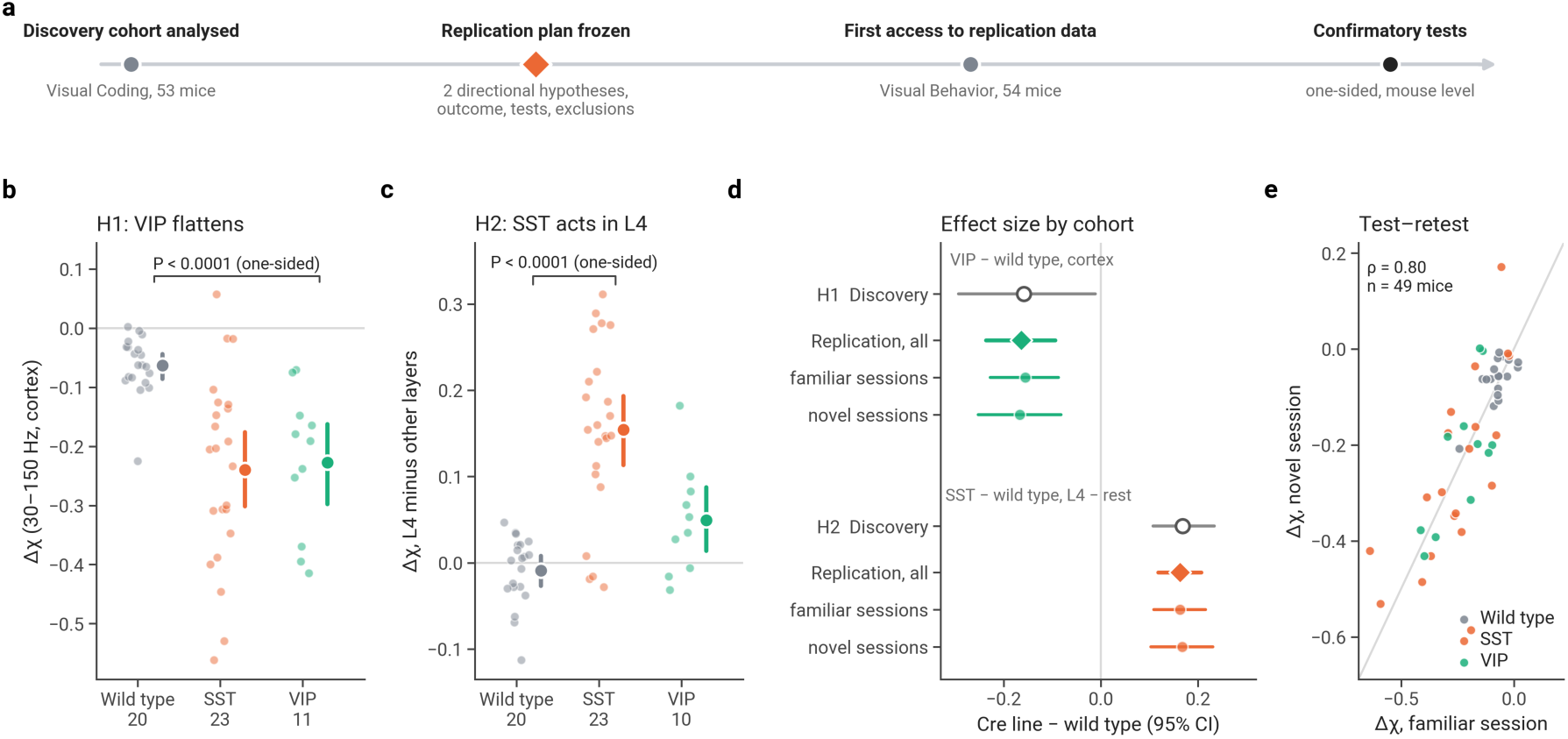
Preregistered external replication. **a**, Timeline: discovery analysis, registration of hypotheses, then first access to the replication cohort. **b**, H1: Δχ per mouse in the replication cohort. **c**, H2: Δχ per mouse within-mouse layer 4 minus other layers. **d**, Effect sizes in the discovery cohort, the full replication cohort and its two independent session halves (mean ± 95% CI). **e**, Stability of the light-induced change within mice across their two replication sessions; gray line, identity. Wild type n = 20, SST n = 23, VIP n = 11 mice (VIP n = 10 with layer 4). One-sided permutation tests.

One discovery result did not generalize. At the highest light intensity in this cohort, SST activation flattened the exponent across the cortex (−0.18 versus wild type) and did not steepen it within layer 4 (−0.05 [−0.12, +0.02]). The layer 4 signature therefore arose here because layer 4 was spared from cortex-wide flattening rather than steepening. We examine this intensity-dependent SST regime below.

### Light intensity determines the SST spectral signature

These analyses were not preregistered. We re-extracted level-resolved, bleed-cleaned spectra, within-trial spectrograms and spike–LFP coupling from every session of both cohorts (Methods).

The SST signature changed qualitatively with light intensity (Fig. 6e and Extended Data Fig. 7). At the lowest intensity of each replication session, SST activation steepened in layer 4 relative to the wild type (+0.05, P = 0.013) and left the other layers unchanged, reproducing the discovery pattern. With stronger light, the supra- and infragranular layers flattened progressively (highest intensity: −0.20 and −0.22, both P < 0.001), whereas layer 4 was relatively spared (−0.05, P = 0.23). The difference between layer 4 and the other layers therefore increased with intensity (+0.04, +0.06 and +0.16). In the discovery cohort, layer 4 steepening appeared at the middle and highest intensities (+0.25 and +0.18; layer 4 minus the remaining P ≤ 0.0002) and was absent at the lowest intensities.

**Figure 6:**
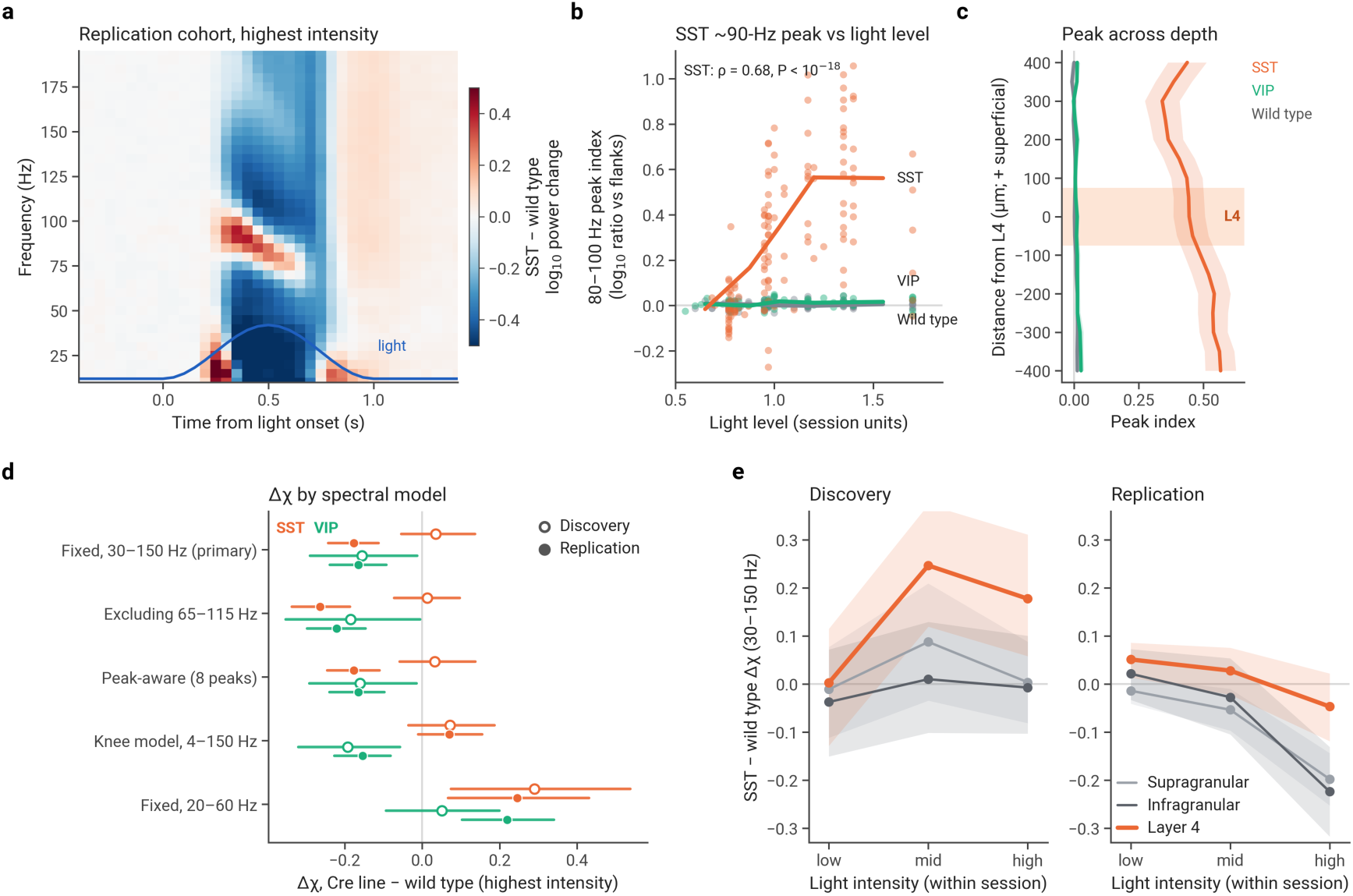
Light intensity determines the SST spectral signature. **a**, SST minus wild-type change in power (log₁₀, relative to the prelight period) over time and frequency at the highest intensity, replication cohort (mouse means); blue line, light ramp. A narrowband oscillation near 90 Hz appears in the rising phase and slows as the light decreases, while low-gamma power is suppressed. **b**, 80–100 Hz peak index (light/baseline power at 80–100 Hz relative to its flanks) against absolute light level, one point per session and level; lines, binned medians. **c**, Peak index as a function of distance from CSD-defined layer 4 (mean ± s.e.m. across mice). **d**, Cre line minus wild-type Δχ at the highest intensity for five spectral models, discovery (open) and replication (filled) cohorts (mean ± 95% CI). **e**, SST minus wild-type Δχ by layer and light intensity in each cohort (mean ± 95% CI). All analyses in this figure are exploratory.

A strong SST drive also produced a transient narrowband oscillation (Fig. 6a). It emerged approximately 0.3 s into the ramp, peaked near 90 Hz at 0.4 s, slowed to approximately 70 Hz as the light declined, and disappeared by 0.7 s. Over the same period, the 30–50 Hz power decreased by up to 0.54 log₁₀ units relative to that of the wild type. Oscillation was present in 21 of the 23 SST mice and in no wild-type or VIP mice. Its amplitude increased monotonically with the absolute light level (Spearman ρ = 0.68, P < 10⁻¹⁸) and was absent at the lowest levels (Fig. 6b). It spans the entire cortical depth and is slightly greater in the deep layers than in layer 4 (Fig. 6c). In the discovery cohort, which used weaker light, no session showed a peak above wild-type levels; only the four laser-stimulated SST sessions showed relative sparing of 80–100 Hz power.

The two interneuron classes differed sharply in how robust their effects were to the spectral model (Fig. 6d). The VIP effect over 30–150 Hz was unchanged when 65–115 Hz was excluded, when up to eight peaks were modeled, or when a knee was added (−0.15 to −0.22 in both cohorts, all P ≤ 0.003). It was absent or reversed below 60 Hz, so the VIP flattening was carried out at frequencies above 60 Hz. The high-intensity SST flattening in the replication cohort persisted when the peak range was excluded (−0.26) or modeled (−0.18) but disappeared with a knee model (+0.07, P = 0.14). Over 20–60 Hz, SST activation steepened the spectrum in both cohorts (+0.29, P = 0.003, and +0.25, P = 0.022). The SST flattening at high intensity therefore reflects a change in spectral curvature, with strong suppression of low-gamma power and relative sparing at higher frequencies, rather than the narrowband peak alone.

Optotagged SST neurons fired at high rates during strong light but showed no rhythmicity near 90 Hz in their spike-train spectra and near-zero phase consistency with 80–100 Hz LFP (median pairwise phase consistency −0.0001 during light versus 0.0016 at baseline; n = 473 units; Extended Data Fig. 8). Their spike–field coherence at 80–100 Hz increased during light (0.021 versus 0.013), but this measure used each unit’s own recording site and may include its spike waveform. These data therefore do not identify the generator of the oscillation.

### A measurement model shows that the sign of an exponent change depends on how it is measured

The exploratory results left three questions that the data alone could not answer, because each fitting method sees a different part of the spectrum. We therefore built a forward model that generates LFP spectra analytically from synaptic currents (AMPA and GABA-A conductances driven by Poisson inputs [7]), spike waveforms, a narrowband peak, a spectral knee and a noise floor, and passes every spectrum through the same fitting code as the data (Methods). No parameter was fitted to the optogenetic effects; the model makes predictions that we then compared with the observations (Fig. 7).

**Figure 7:**
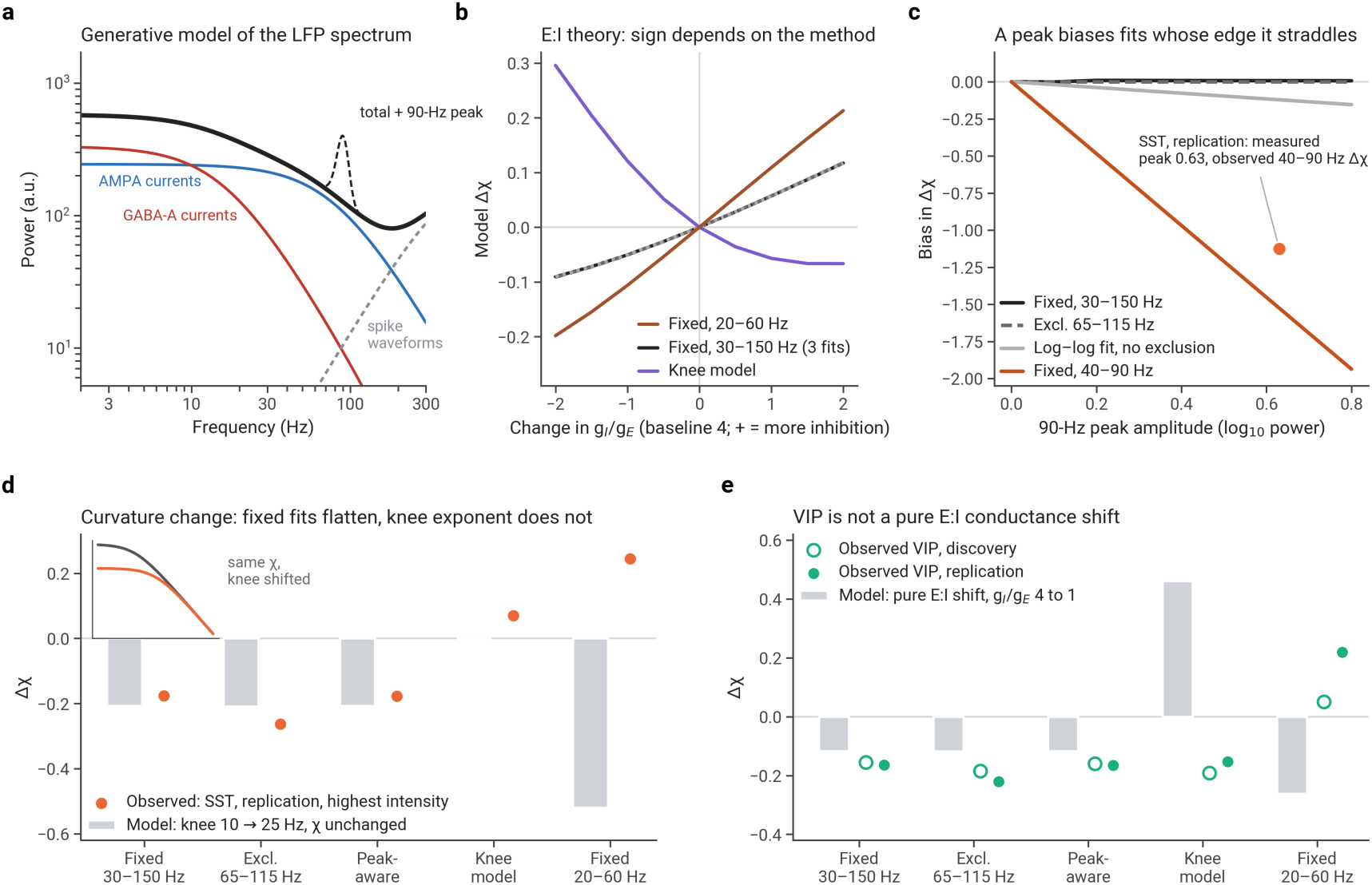
A forward measurement model shows that the reported exponent depends on the fitting method. **a**, Model components: synaptic currents (AMPA and GABA-A conductances driven by Poisson inputs), spike waveforms, a narrowband peak, a spectral knee and a noise floor, measured with the analysis’s own fitting methods. **b**, Calibration of each method to the inhibitory-to-excitatory conductance ratio. **c**, Bias produced by a 90-Hz peak of increasing amplitude; dot, observed SST 40–90 Hz change at the independently measured peak amplitude. **d**, Knee shift with the exponent held constant versus observed SST changes. **e**, Pure E:I shift (ratio 4 → 1) versus observed VIP changes; open, discovery; filled, replication. No parameter was fitted to the optogenetic effects.

Three results changed how the data should be read. First, the sign of an excitation–inhibition (E:I) change depends on the method: raising the inhibitory-to-excitatory conductance ratio steepened fixed-range fits (+0.053 per unit over 30–150 Hz; +0.104 over 20–60 Hz) but flattened the knee-model exponent (about −0.09 per unit; Fig. 7b). Second, the VIP effect is not a pure conductance shift: even an extreme shift towards excitation (ratio 4 → 1) flattened 30–150 Hz fits by only −0.12 and predicted the opposite of what VIP activation produced for the knee model (+0.46 versus −0.15 to −0.19) and over 20–60 Hz (−0.26 versus +0.05 and +0.22), in both cohorts (Fig. 7e). Third, the SST signature has two components: a curvature change (knee shift from 10 to about 20–25 Hz) reproduced all four 30–150 Hz readouts, including the null knee-model result, whereas the 20–60 Hz steepening required a separate low-gamma suppression, which we observed directly (30–50 Hz power −0.54 log₁₀ units versus wild type; Fig. 7d). The ∼90-Hz oscillation biased only fits whose upper edge lay inside it (predicted 40–90 Hz bias −1.5 to −1.9 at the independently measured peak size; observed −1.13; Fig. 7c), not the 30–150 Hz analyses. Finally, an additive spike-waveform model predicted the VIP bleed contribution (−0.030 versus −0.028 observed) but gave the wrong sign for PV and failed at the channel level (r = −0.05), supporting time-domain rather than frequency-domain removal.

### A circuit constrained only by firing reproduces the VIP and SST signatures but not the PV signature

We next asked whether a plausible circuit, driven the way the experiment drove it, produces these spectral changes. We simulated a conductance-based network of 2,000 pyramidal, 250 PV, 150 SST and 100 VIP neurons with literature-based connectivity [17], recorded every synaptic current onto pyramidal cells separately and computed the LFP with a weighted-sum proxy [30] and four alternatives (Methods; Fig. 8a). Only firing was tuned: background drive to the measured spontaneous rates and the light amplitude of each line to the light-evoked rate of its optotagged units. Untagged firing changes were then predictions and matched in sign and approximate size (Fig. 8b).

**Figure 8:**
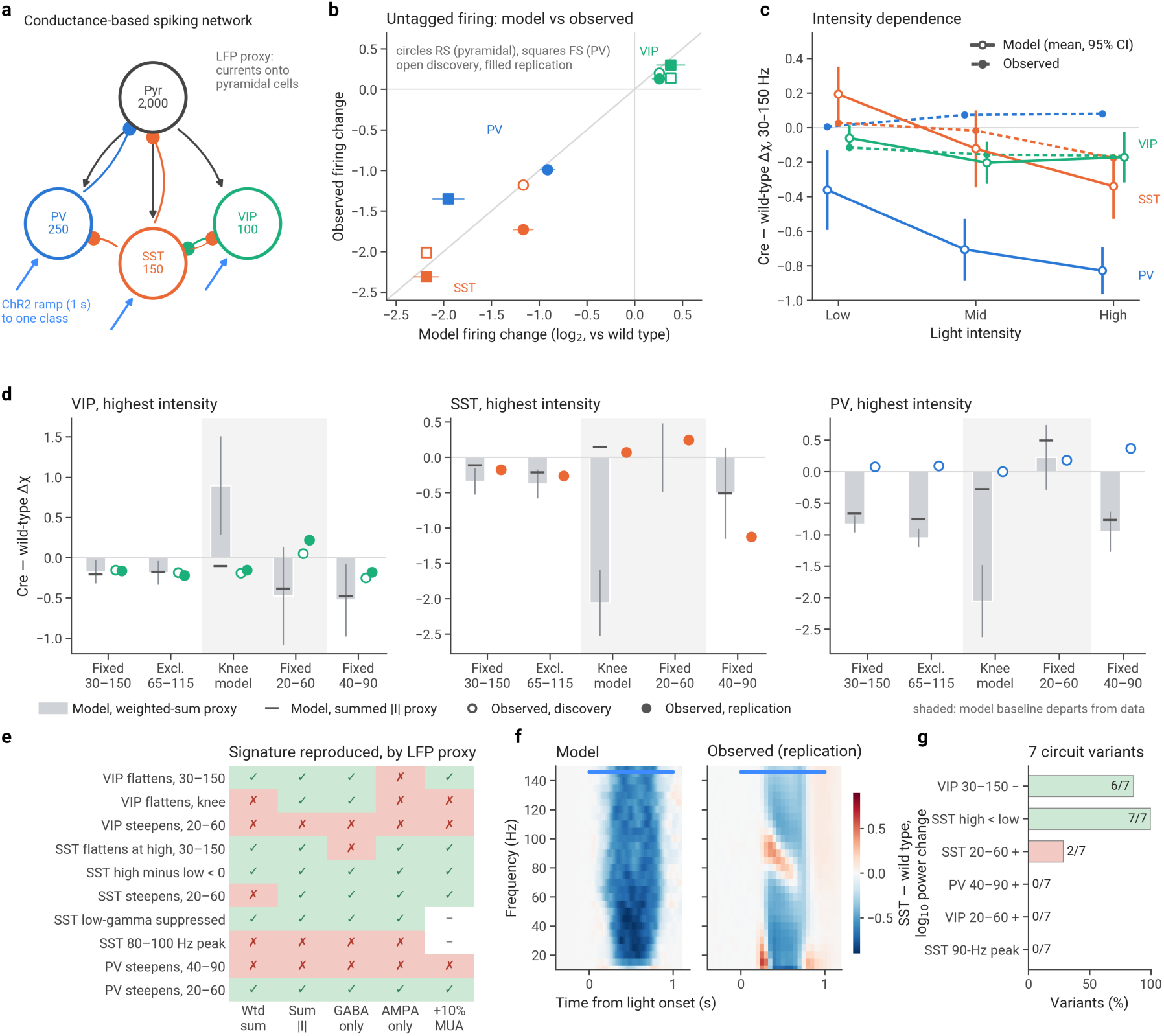
A spiking circuit constrained only by firing reproduces the VIP and SST signatures but not the PV signature. **a**, Network of 2,000 pyramidal, 250 PV, 150 SST and 100 VIP neurons; ChR2 ramp to one class. **b**, Untagged firing change, model versus observed (log₂, versus wild type); circles RS, squares FS; open discovery, filled replication. **c**, Intensity dependence of the 30–150 Hz Δχ (model mean and 95% CI across six network instances; observed, replication). **d**, Fingerprints across fitting methods at the highest intensity; shaded bands mark where the model’s baseline departs from the data. **e**, Signatures reproduced under five LFP proxies. **f**, SST-minus-wild-type spectrograms, model and observed. **g**, Fraction of seven valid circuit variants reproducing each signature.

The network reproduced the VIP flattening over 30–150 Hz (−0.17 [−0.32, −0.03] versus −0.16 observed) and its dependence on intensity, and the intensity-dependent reversal of the SST effect (+0.19, −0.12 and −0.34 at the three intensities versus +0.03, −0.02 and −0.18 observed; Fig. 8c,d). Recording currents separately traced both to named mechanisms. VIP flattening came from inhibitory currents (GABA-only proxy −0.26, AMPA-only +0.02): VIP cells silence SST cells, which removes slow (20-ms) dendritic inhibition from pyramidal cells. The SST reversal reflected a change of regime, from added slow SST current at low intensity to collapse of network-driven currents at high intensity. The network failed, under every proxy and circuit variant, for the PV steepening (−0.83 versus +0.08), the VIP 20–60 Hz steepening and the ∼90-Hz oscillation (Fig. 8e–g). Targeted modifications did not rescue the PV result without breaking others: treating PV currents as perisomatic in a soma–dendrite dipole proxy reduced the error (−0.49) without reversing it, and strengthening local recurrent excitation (3.7% of the excitatory drive onto pyramidal cells in the default network) with matched inhibition steepened the 40–90 Hz exponent (+0.51) but abolished the VIP and SST signatures and over-suppressed firing (Methods). These conclusions were robust: an independently re-tuned and re-calibrated network reproduced the same qualitative pattern (VIP −0.26; SST +0.19 → −0.49; PV −0.89), although effect sizes varied by up to 50%, so we treat the circuit model as mechanistic and directional rather than quantitative (Extended Data Fig. 9).

### An endogenous Vip-up, Sst-down state tests the conditional readout

Optogenetic activation shows what a cell type can do to the exponent but imposes synchronous, nonphysiological activity. We therefore asked whether a naturally occurring state in which the same cell types change activity in opposite directions moves the exponent. In the change-detection task of the replication cohort, images flash every 750 ms and flashes are omitted at random (nominal probability 5%; effective rate about 3% because the flash before a change and the flash after an omission are never omitted [29]; omissions violate stimulus-timing expectation and engage VIP cells [31]). We compared the 0.25–0.75 s window after omitted flashes with matched ordinary gray periods (Fig. 9a).

**Figure 9:**
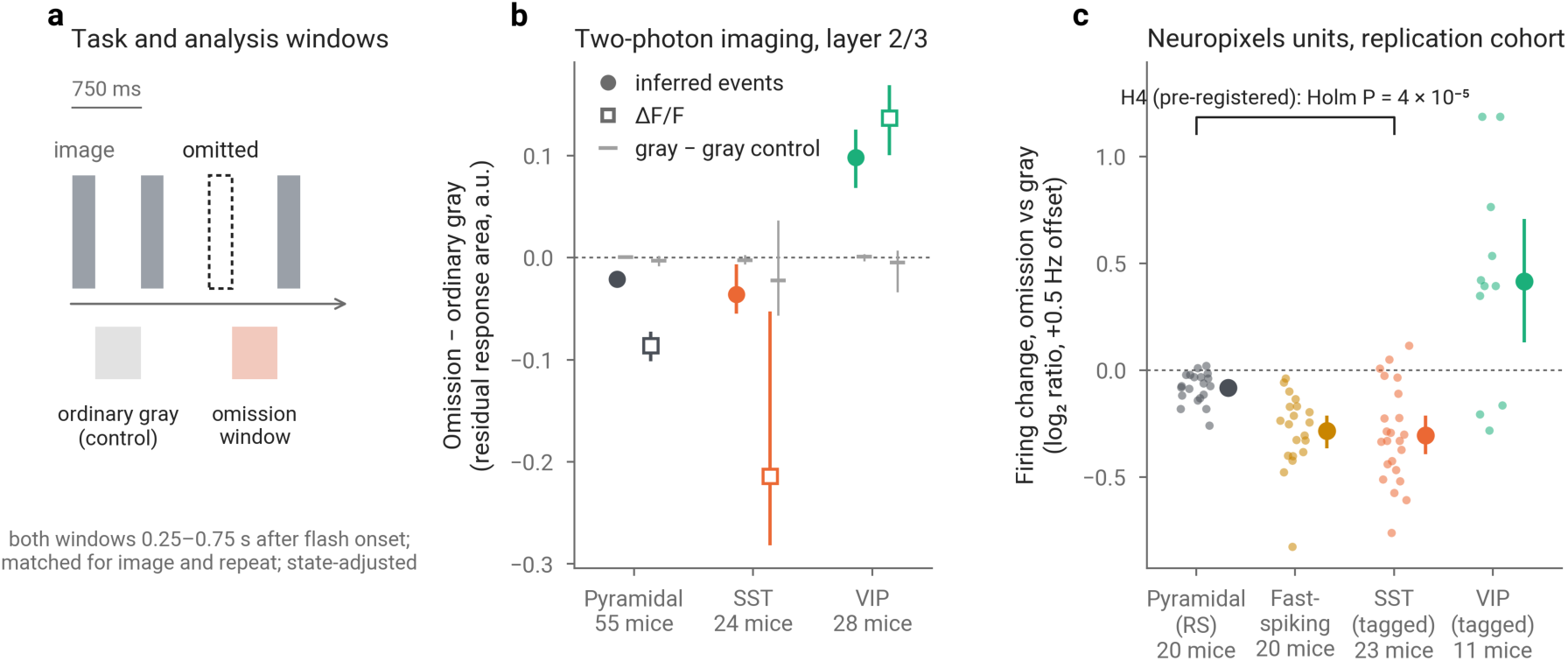
Stimulus omissions engage an endogenous Vip-up, Sst-down state in two-photon and Neuropixels recordings. **a**, Task schematic: images (250 ms) alternate with gray (500 ms); about 3% of flashes are effectively omitted. Activity 0.25–0.75 s after an omitted flash is compared with ordinary gray periods. **b**, Two-photon imaging of layer 2/3 (107 mice; exploratory): omission-minus-gray difference in residual response area for inferred events (filled) and ΔF/F (open), 95% whole-mouse bootstrap CIs; gray dashes, the same contrast between two ordinary gray periods (control). **c**, Neuropixels units (replication cohort): each dot is a mouse mean Δlog₂((ω + 0.5)/(g + 0.5)); large markers, mean and 95% CI. Pyramidal (RS, wild type, 20 mice) and SST (optotagged, 23 mice) form preregistered H4 (Holm P = 4 × 10⁻⁵); fast-spiking (20 mice) and VIP (11 mice) are descriptive.

Omissions produced a Vip-up, Sst-down state. In two-photon imaging of layer 2/3 (107 mice; exploratory [32]), omissions increased Vip activity and decreased Sst and pyramidal activity, both for inferred events and for ΔF/F (Vip +0.137 [0.100, 0.169]; Sst −0.214 [−0.282, −0.053]; pyramidal −0.086 [−0.101, −0.072], ΔF/F; q ≤ 6 × 10⁻⁴), while the same contrast between two ordinary gray periods was null in every class (Fig. 9b). We then tested the pattern prospectively in Neuropixels spikes of the 54 replication mice, with hypotheses frozen before any omission data were read. Optotagged SST units (−0.30 [−0.39, −0.21] log₂) and wild-type regular-spiking units (−0.081 [−0.113, −0.051]) decreased their firing (preregistered H4, Holm-adjusted P = 4 × 10⁻⁵), fast-spiking units decreased, and the few tagged VIP units increased (+0.42 [0.13, 0.71]; descriptive; Fig. 9c).

The preregistered exponent test confirmed a flattening during omissions (H1: Δχ = −0.0166 [−0.0228, −0.0105], Holm-adjusted P = 4 × 10⁻⁵), present in all genotypes, but about tenfold smaller than with optogenetic VIP activation and dependent on the fitting method: it was unchanged with up to eight peaks (−0.0165), vanished when 65–115 Hz was excluded (−0.003 [−0.009, 0.002]) and reversed under a knee model (+0.071 [0.054, 0.088]; Fig. 10c). The two further preregistered predictions failed (H2, a larger flattening above 60 Hz than in 20–60 Hz, was reversed in all 54 mice; H3, a dose–response with sequence length, was null). The spectra explain the method dependence (exploratory; Fig. 10a,b): power rose broadly above about 25 Hz (+6.6% [5.4, 7.9] at 60–150 Hz), similarly in every genotype, and fell steeply below 20 Hz, as expected if ordinary gray windows still contain the tail of the preceding flash-evoked potential. Across the four fitting methods, the omission fingerprint had the sign pattern that the measurement model predicts for a modest shift towards excitation (conductance ratio 4 → 3.7), unlike the VIP optogenetic fingerprint, whereas a pure increase in spiking predicted the wrong knee-model sign (Extended Data Fig. 9a).

**Figure 10:**
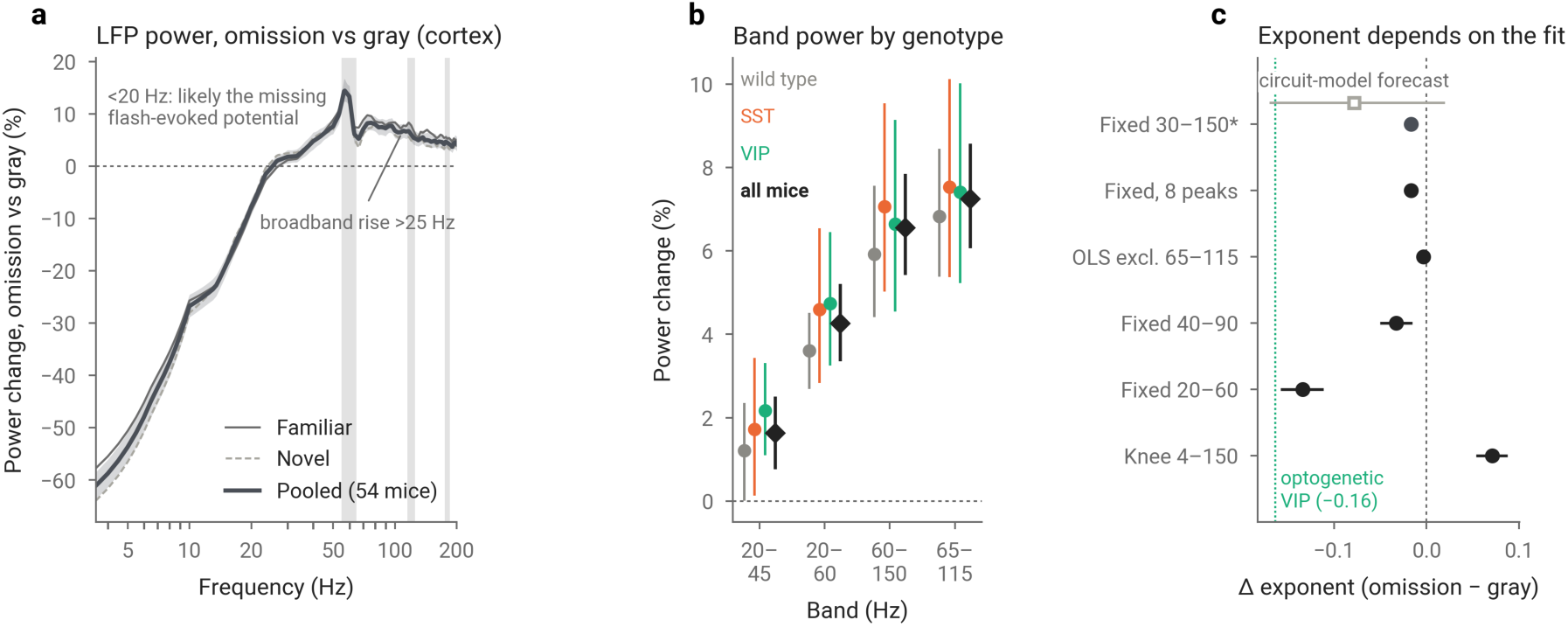
The omission state raises broadband high-frequency power; the exponent change is small and method dependent. **a**, Omission/gray power ratio (percent change) across cortical channels and mice (n = 54); shading, 95% CI; gray bars, line-noise bands. **b**, Band-power change by genotype (wild type 20, SST 23, VIP 11 mice) and all mice (diamonds). **c**, Exponent change under the registered fit (*, fixed 30–150 Hz; H1) and alternative specifications; open square, circuit-model forecast; dotted line, optogenetic VIP effect (replication). Panels a and b and the alternative specifications in c are exploratory.

Why does high-frequency power rise when regular-spiking firing, as measured by the preregistered log contrast, falls? Among 9,322 wild-type regular-spiking units, 53.6% decreased their rate, but summed firing increased by +0.24 Hz per unit [0.15, 0.32]; the most active quartile contributed 65% [56, 78] of the increase (Extended Data Fig. 10). Total excitatory output therefore rose while most neurons fired less. This dissociation explains why the circuit model, tuned to typical-cell (log) changes, had forecast a larger flattening for omissions (−0.078 [−0.170, +0.020]) than observed. During optogenetic activation, by contrast, typical-cell and summed changes agreed in sign for every line (for example, replication VIP regular-spiking +0.12 log₂ and +1.5 Hz; SST −1.72 log₂ and −4.0 Hz), so typical-cell tuning is adequate there.

### The optogenetic effects are robust to off-target light, fitting method, time and recording day

Light delivered to the brain can activate the retina and evoke visual responses even without an opsin [33]. Wild-type mice indeed responded to the light (Extended Data Fig. 11a,b): the exponent flattened in a dose-dependent way (highest intensity −0.092 [−0.122, −0.060] in the discovery and −0.064 [−0.087, −0.045] in the replication cohort), 80–100 Hz power rose, and cortical regular-spiking and fast-spiking units increased their firing (+1.1 and +6.1 Hz, discovery). Units in the visual thalamus (LGd) of the replication cohort responded as well (+1.4 Hz [0.4, 2.4]), consistent with a partly visual, retinal origin, and hippocampal units responded in both cohorts, consistent with a local effect of light. Because every contrast in this study is Cre line minus wild type at the same intensity, such genotype-independent effects cancel if they are additive; at the highest intensity the VIP effect was 1.7–2.6 times larger than the wild-type response, and the SST signature reversed sign with intensity whereas the wild-type response did not. We nonetheless report the wild-type response as an explicit limitation.

The effects had the same sign with every estimator. A censored regression that excludes a fixed 65–115 Hz band, the most reliable estimator in recent method comparisons [34], reproduced the VIP flattening (−0.19 [−0.35, −0.00] discovery; −0.22 [−0.30, −0.15] replication), the SST layer-4 signature (+0.17 in both cohorts) and the high-intensity SST flattening (−0.26 [−0.34, −0.19]; Extended Data Fig. 11e). Effects were present in both V1 and the higher visual areas. A non-stationary oscillation can, however, inflate a static exponent estimate [35]. Time-resolved fits with peaks modelled (Extended Data Fig. 11c) showed that the VIP flattening was confined to the peak of the ramp (−0.19 [−0.27, −0.10] at 0.3–0.5 s, replication) and tracked broadband 80–100 Hz power over time (ρ = −0.97). By contrast, during the transient SST oscillation the modelled exponent change was small (−0.04 [−0.10, 0.01]) while 80–100 Hz power rose by 0.36 log₁₀ units, indicating that much of the high-intensity SST flattening in static spectra reflects the oscillation and curvature rather than a change of slope, in line with its disappearance under the knee model.

Effects were reliable. In the replication cohort, mouse-level Δχ correlated across the two recording days (familiar and novel images; ICC(2,1) = 0.78, ρ = 0.80, n = 49; Extended Data Fig. 11d), and both Cre − wild-type effects were reproduced on each day separately (SST −0.18 and −0.20; VIP −0.16 and −0.16). A hierarchical bootstrap that resampled sessions within mice gave the same intervals (SST [−0.25, −0.10]; VIP [−0.24, −0.09]). Equivalence testing qualified the nulls (Extended Data Fig. 11f): with 7–23 Cre mice, the cortex-wide PV and SST effects in the discovery cohort cannot be declared equivalent to zero within ±0.05 (achievable bounds 0.08–0.16) and should be read as absence of evidence, whereas the preregistered omission H3 null was equivalent to zero within ±0.004.

## Discussion

Using cell type-specific optogenetic activation as a ground truth, we found that the LFP aperiodic exponent follows the sign of inhibitory circuit manipulations but not as a single scalar. Disinhibition through VIP interneurons flattened the spectrum in every layer, and this effect replicated, as a preregistered hypothesis, with the same magnitude in an independent cohort with a different task, rig and light source. PV activation steepened the spectrum mainly in the gamma band. SST activation left a laminar signature centered on layer 4 that also replicated, while its cortex-wide sign depended on light intensity.

### What the exponent reads

VIP activation produced the flatter spectrum expected from a shift towards excitation [7], with a magnitude (approximately 0.16) comparable to the effects reported for arousal, anesthesia and aging in humans [3,4]. Its fingerprint across fitting methods, however, was not that of a static excitation–inhibition conductance shift: a measurement model predicted the opposite sign for the knee model and for 20–60 Hz, and a firing-constrained circuit model attributed the 30–150 Hz flattening to the loss of slow, SST-mediated dendritic inhibition after VIP cells silence SST cells [17–19]. The effect is thus a circuit-level change in synaptic timescales, consistent with recurrent-network simulations in which the spectral slope does not track the E:I conductance ratio [36]. The mirror-image result of VIP suppression in mouse V1, which steepens the spectrum and reduces firing [37], supports the same interpretation. Pan-VIP activation also recruits CCK-expressing VIP subtypes that inhibit pyramidal cells directly [38], which may explain why only a net increase in regular-spiking firing was observed and why the VIP fingerprint departs from a pure disinhibition account. Pharmacological shifts of E:I balance in awake humans move the exponent over 20–50 Hz in the predicted directions [39], precisely the band in which VIP activation steepened rather than flattened the spectrum here: global, receptor-level shifts and cell-type-restricted circuit manipulations therefore need not map onto the exponent in the same way. The PV and SST results show that “steeper means more inhibition” holds only conditionally. PV-mediated perisomatic inhibition affects the gamma band, consistent with the role of PV cells in gamma generation [13,14,40]; PV suppression also steepens the spectrum despite increased spiking [37], indicating that PV effects on the exponent are mediated by synchrony rather than by rate, which may explain why an asynchronous point-neuron network reproduced neither. SST-mediated dendritic inhibition did not steepen the cortex-wide 30–150 Hz spectrum; its high-intensity effect combined a change in spectral curvature with low-gamma suppression.

### Laminar specificity

The SST effect peaked in CSD-defined layer 4, in two cohorts and with two independent depth estimates. Two features of layer 4 could explain this: it receives the main thalamic input, and its SST cells, unlike Martinotti cells in layers 2/3 and 5, preferentially inhibit PV cells rather than pyramidal dendrites [12]. Our data cannot separate these explanations, but they show that a laminar average, or a scalp signal, can hide an inhibitory effect confined to one layer.

### Contamination and intensity

The spike waveforms contributed up to a third of one effect and dominated the high-frequency LFP on a minority of the channels. Studies that relate the exponent to firing or to optogenetic manipulations should remove or model this contamination explicitly [21–23]. The SST results also show that the same manipulation can produce qualitatively different spectra at different strengths. A moderate SST drove steepened layer 4, and the low-gamma range occurred in both cohorts. The strong drive suppressed low-gamma power across the column, evoked a transient ∼90 Hz oscillation, and flattened the 30–150 Hz oscillation fit everywhere except in layer 4. This flattening vanished under the knee model, whereas the VIP effect survived every model. A single inhibitory manipulation can therefore move the conventional exponent in either direction depending on its strength, and part of that movement reflects changes in spectral curvature and narrowband activity rather than in the aperiodic slope itself. We could not identify the generator of the oscillation: Optotagged SST cells did not fire rhythmically at its frequency, which suggests a network origin, such as interactions between disinhibited or rebounding PV and pyramidal cells, but this remains to be tested.

### A natural state and summed firing

A natural Vip-up, Sst-down state, evoked by stimulus omissions and replicated prospectively in spikes, did flatten the exponent, and its fingerprint resembled the E:I prediction more closely than optogenetic VIP activation did. The effect was, however, about ten times smaller and depended on the spectral model, whereas broadband high-frequency power changed robustly and rose together with summed excitatory output, consistent with evidence that high-frequency LFP power reflects synaptic input from synchronously co-active populations rather than local spike leakage [41]. Network models that map cell-type activity to LFP spectra should therefore be constrained by summed rates in heterogeneous natural states; typical-cell metrics suffice only under strong, uniform drive such as optogenetic activation.

### Models

The two models are complementary tests rather than fits. The measurement model shows how each fitting method reads a known change, in line with evidence that the exponent depends on the fitting range and model [42,43]; the circuit model shows which observations follow from known connectivity and measured firing. Both fail for the VIP 20–60 Hz steepening, the PV steepening and the ∼90-Hz oscillation, which therefore require ingredients outside point-neuron networks: perisomatic versus dendritic current geometry, laminar structure and dipoles [44], and synchrony-generating PV circuitry [40,45]. Targeted tests support this: neither current geometry nor stronger recurrent excitation alone rescued the PV result, and the default network already produced a gamma rhythm (59 Hz), which points to their combination in a laminar, multicompartment network. Spike-waveform contributions were not additive at the channel level, unlike the approximately linear single-neuron contributions predicted for scalp EEG [46], probably because spike-locked synaptic currents and electrode geometry dominate close to the source.

### Limitations

Light-induced effects are controlled in wild-type mice but cannot be excluded entirely; light also reaches the hippocampus in some Cre mice, so we restricted inferences to the visual cortex. The optogenetic protocol was not designed for this study: ramps were short, intensities were low, and laser power differed between cohorts. ChR2 activation produces synchronous, nonphysiological recruitment, and our manipulations are gain-of-function only. The within-mouse relationship between fast-spiking firing and the exponent was not robust across subsamples and is reported as exploratory (Extended Data Fig. 12). Finally, these are mouse LFP recordings; extrapolating to human EEG signals requires care because scalp signals integrate across layers and areas. The models use point neurons and current-sum proxies without laminar or dendritic geometry, so the layer-4 SST result could not be tested; circuit-model effect sizes changed by up to 50% after re-tuning; and the measurement model adds components that, as the spike-waveform check showed, can interact. The omission analyses in two-photon data and the spectral-shape follow-up were exploratory, and the low-frequency decrease during omissions probably reflects the absent flash-evoked potential. Light alone, without an opsin, flattened the exponent in wild-type mice by about 40–60% of the VIP effect, partly through visual pathways; our contrasts remove this component only if it is additive across genotypes. With 7–12 Cre mice per line in the discovery cohort, the cortex-wide PV and SST nulls are not equivalence-tested nulls.

### Implications

The aperiodic exponent is a valid but conditional readout of the inhibitory circuit state. Its interpretation should specify the frequency range, the laminar or spatial scale, and whether narrowband activity overlaps the fit range. The cell type-specific ground truth of this kind, ideally extended to silencing experiments and to graded intensities, should become a standard benchmark for field-potential markers of E–I balance, including those used clinically in epilepsy, anesthesia monitoring and neuropsychiatric disorders.

## Methods

### Datasets and animals

We used two public datasets from the Allen Institute MindScope Program. The discovery cohort was the Visual Coding Neuropixels dataset [26] (58 sessions, one per mouse; wild-type C57BL/6J, Pvalb-IRES-Cre;Ai32, Sst-IRES-Cre;Ai32 and Vip-IRES-Cre;Ai32 [47–49]). The replication cohort was the Visual Behavior Neuropixels dataset [29] (manifest v0.5.0; C57BL/6J, Sst-IRES-Cre;Ai32 and Vip-IRES-Cre;Ai32; two sessions per mouse with familiar and novel image sets). Surgical, recording and histological procedures are described in the dataset publications; all procedures were approved by the Allen Institute IACUC. Recordings used up to six Neuropixels 1.0 probes [27] targeting the visual cortex, thalamus and hippocampus. Sessions flagged for abnormal histology or abnormal activity were excluded (AllenSDK default). Four early wild-type discovery sessions had no optogenetic block, and one PV session had no LFP, leaving 53 discovery mice with LFP (26 wild-type, 7 PV, 12 SST, and 8 VIP). In the replication cohort, 103 sessions from 54 mice were analyzed (20 wild-type, 23 SST, 11 VIP); all wild-type mice were subjected to the light protocol.

### Optogenetic protocol

At the end of each session, blue light was delivered through a fiber above the visual cortex (LED or laser in the discovery cohort; laser in the replication cohort). The protocol included 1-s raised-cosine ramps, single 5–10-ms pulses and, in the discovery cohort, pulse trains at three intensities. The ramps were used for spectral analysis, and the pulses were used for optotagging [28].

### LFP preprocessing and spectral estimation

LFP (1,250 Hz in the discovery cohort and 2,500 Hz in the replication cohort; every fourth channel, 40-µm vertical spacing) was read directly from the NWB files and converted to microvolts. For each ramp trial, baseline (−0.7 to −0.1 s) and light (0.2–0.8 s) segments were extracted, and power spectra were estimated per channel via Welch’s method (0.3-s windows, linear detrending) and averaged across trials of the same intensity. Line noise bands (55–65, 115–125, 175–185 Hz) were replaced by linear interpolation in log–log space.

### Aperiodic parameterization

The aperiodic exponent and offset were estimated with specparam/FOOOF 1.1.1 [8] in fixed (no-knee) mode (peak width 4–40 Hz, at most 4 peaks, minimum peak height 0.1) over 30–150 Hz (primary), 40–90, 60–150 and 20–45 Hz. Channels with R² < 0.8 at baseline or during light were excluded. Robustness analyses used ordinary least squares in log–log space and IRASA [9] (resampling factors of 1.10–1.90). The outcome was Δχ = χ(light) − χ(baseline) at the highest intensity, averaged over channels in V1 and higher visual areas.

### Spike-waveform bleed removal

For every unit passing quality control, spike-triggered averages of the >20 Hz high-pass LFP (−5 to +8 ms, up to 5,000 spikes, Tukey window α = 0.4) were computed on all channels within 120 µm of the unit’s peak channel. Templates were convolved with each unit’s spike trained inside the analysis windows and subtracted from the raw LFP before spectral estimation. As a null, the same procedure was repeated with each spike time jittered by a random 20–100 ms, which preserves rates but destroys waveform alignment. The bleeding fraction was the 30–150 Hz power of the subtracted signal divided by that of the raw LFP. Validation on a ground-truth simulation run through the same template code, and on synthetic NWB files with planted contamination, is shown in Extended Data Fig. 3.

### Laminar assignment

We used the flash-evoked CSD provided with each probe (second spatial derivative of the LFP; Allen sign convention, sinks positive) [24,25]. Layer 4 was the strongest early (25–75 ms) sink within the cortex at a relative depth of 0.25–0.65 (0 = pia, 1 = white matter); if none was plausible, the strongest negative extremum in that range was used, and probes without either were excluded from laminar analyses. Channels within ±75 µm were assigned to layer 4, and channels above or below were assigned to the supra- or infragranular layers. The difference between L4 and other layers was computed within each session.

### Units, quality control and optotagging

Units were included if the amplitude cutoff was ≤ 0.1, the presence ratio was ≥ 0.95 and the ISI violations were ≤ 0.5 and were classified as fast-spiking (waveform duration ≤ 0.4 ms) or regular-spiking. A unit was Optotagged if, after single pulses, its firing rate in a 1–9-ms window was at least twice its baseline rate, it responded on at least 25% of trials, and its median latency was ≤ 8 ms. Firing during ramps was compared between light and baseline windows.

### Statistics

The unit of inference was the mouse. Channel values were averaged within sessions and, in the replication cohort, sessions within mice. Group differences were tested with two-sided label‒permutation tests (discovery; 10,000–20,000 permutations; Holm correction across three genotypes) and one-sided permutation tests for the preregistered hypotheses (replication; 20,000 permutations, smallest attainable P = 5 × 10⁻⁵). The confidence intervals were percentile bootstraps over mice (5,000 resamples); the effect sizes are Hedges’ g. Robustness analyses used linear mixed models with mice as random effects (restricted maximum likelihood with the BFGS optimizer; the default L-BFGS optimizer returned a degenerate fit), mouse-clustered regression, leave‒one‒mouse‒out and split‒half analyses.

### Preregistration of the replication

The replication plan was written and time-stamped before any replication data were accessed. It specified the cohort and exclusions, the outcome and pipeline (identical to the discovery pipeline), two primary one-sided hypotheses (H1: VIP − wild-type Δχ < 0; H2: SST − wild-type L4 minus other layers Δχ > 0), fallback hypotheses if wild-type mice lacked the light protocol (not needed), secondary analyses and success criteria (one-sided P < 0.05 with the discovery sign). Analyses not in the plan are labeled exploratory.

### Exploratory analyses

After replication, a separate extraction pass was saved for every session of both cohorts: baseline and light spectra of every cortical channel at every light intensity (raw and bleed-cleaned), within-trial spectrograms at the highest intensity (0.2-s windows every 50 ms) and, for each quality-controlled cortical unit, spike-train, LFP and cross spectra with the nearest LFP channel and pairwise phase consistency [50] at 80–100 and 30–50 Hz. The following spectral models were compared: fixed specparam over 30–150 Hz (primary), log–log regression excluding 65–115 Hz, specparam with up to eight peaks (width 2–60 Hz), specparam with a knee over 4–150 Hz, and fixed specparam over 20–60 Hz. The peak index was the mean light/baseline log₁₀ power ratio at 80–100 Hz minus the mean of its flanks (66–76 and 104–114 Hz). Light levels were ranked within each session; in the replication cohort, absolute level values were also used for dose–response analysis. All exploratory tests are two-sided and uncorrected.

### Measurement model (Model A)

Model spectra were sums of analytic power spectra on the exact Welch grid of the analysis (1,250 Hz, 0.3-s windows, 3.33-Hz spacing, up to 300 Hz):

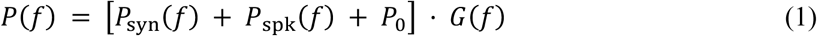

where *P*_syn_(*f*) is the power of the synaptic currents, *P*_spk_(*f*) that of leaked spike waveforms, *P*_0_ a white noise floor (10⁻³ of the mean synaptic power above 150 Hz) and *G*(*f*) an optional narrowband peak (*G* = 1 when absent).

Synaptic currents followed Gao et al. [7]: 8,000 excitatory inputs at 2 Hz and 2,000 inhibitory inputs at 5 Hz drove AMPA (rise/decay 0.1/2 ms) and GABA-A (0.5/10 ms) conductances, weighted by driving forces at a membrane potential *V* = −65 mV (*E*_E_ = 0 mV, *E*_I_ = −80 mV). Each input spike produced a conductance with the double-exponential kernel

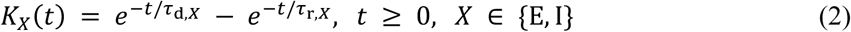

where *τ*_r,*X*_ and *τ*_d,*X*_ are the rise and decay time constants. Its power spectrum is

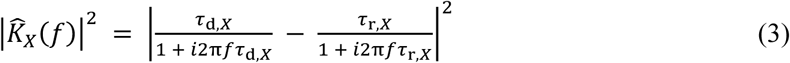

which is flat below a corner frequency of about 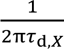 (about 80 Hz for AMPA and 16 Hz for GABA-A) and falls steeply above it. Because the inputs are independent Poisson processes, their spectra add, and the spectrum of the summed current is

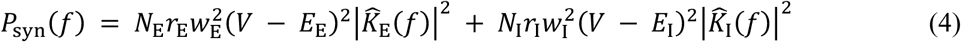

where *N* is the number of inputs, *r* their rate and *w* the synaptic weight. The E:I ratio *ρ* was the ratio of mean inhibitory to mean excitatory conductance,

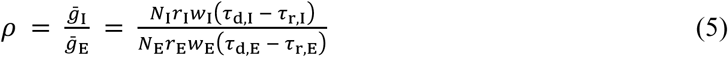

with *w*_E_ = 1 and *w*_I_ set from *ρ* (baseline *ρ* = 4; range 1–6). Raising *ρ* increases the weight of the slowly decaying inhibitory term, which concentrates power at low frequencies and steepens the spectrum in fixed-range fits.

Spike waveforms were Poisson spikes convolved with a derivative-of-Gaussian waveform (*σ* = 0.3 ms), giving

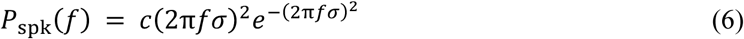

with *c* chosen so that spike waveforms made up a fraction *q* of the 30–150 Hz power,

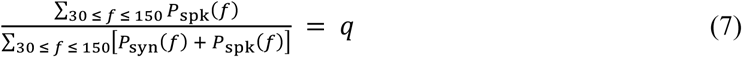

(*q* = 5%, or the measured per-channel fractions for the bleed check). Narrowband peaks were Gaussian bumps in log power,

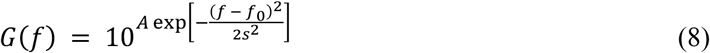

with centre *f*_0_ = 90 or 70 Hz, width *s* = 8 or 12 Hz and amplitude *A* = 0 − 0.8 log₁₀ units. Curvature changes replaced the synaptic spectrum with a Lorentzian,

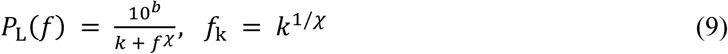

with *χ* = 2 and the knee frequency *f*_k_ moved from 10 to 15–30 Hz, the spectrum being rescaled to keep its mean power above 100 Hz unchanged.

Every spectrum was measured with the fitting code used for the data (fixed 30–150 Hz; log–log regression excluding 65–115 Hz; up to eight peaks; knee 4–150 Hz; fixed 20–60 and 40–90 Hz). The fixed-mode fits model the log spectrum as a line plus Gaussian peaks,

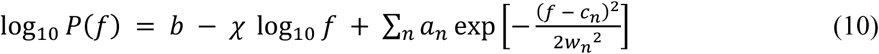

and the knee-mode fit replaces the line with a Lorentzian,

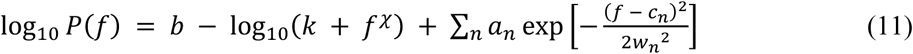

where *b* is the offset, *χ* the exponent, *k* the knee parameter and *a_n_*, *c_n_* and *w_n_* the height, centre and width of peak *n*; the regression fits the line alone, log_10_ *P*(*f*) = *b* − *χ* log_10_ *f*, by least squares. Each method reports

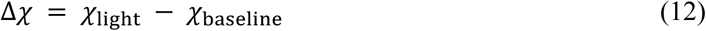

No parameter was fitted to the optogenetic effects. Observed comparison curves were Cre-minus-wild-type log power ratios at the highest intensity (visual cortex, mouse means); the SST peak amplitude was measured independently as the height above a log–log line through its flanks. A two-component decomposition of fingerprints was tried first and rejected as ill-posed (five readouts, five candidates). For the omission comparison, the conductance ratio was lowered from 4 until the fixed 30–150 Hz change matched the observed value, and a 6% increase in spike-waveform power was tested separately.

### Circuit model (Model B)

A conductance-based leaky integrate-and-fire network (2,000 pyramidal, 250 PV, 150 SST and 100

VIP neurons; membrane time constants 20, 10, 20 and 20 ms; threshold −50 mV, s.d. 2 mV; reset −60 mV) was integrated with a 0.05-ms time step. The membrane potential of neuron *i* in population *p* followed

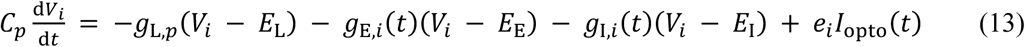

where *C_p_* and *g*_L,*p*_ are the membrane capacitance and leak conductance (*E*_L_ = −70 mV, *E*_E_ = 0 mV, *E*_I_ = −80 mV), *g*_E,*i*_ and *g*_I,*i*_ the total excitatory and inhibitory conductances, *e_i_* the neuron’s ChR2 expression and *I*_opto_(*t*) the light-driven current. When *V_i_* reached its threshold it was reset to −60 mV and held for a refractory period (2 ms; 1 ms for PV). Each synaptic channel *c* (AMPA, and GABA from PV, SST and VIP cells) summed responses to the spikes *t_j_^k^* of its presynaptic neurons *j*,

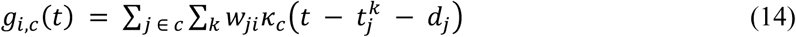

with weight *w*_j*i*_, axonal delay *d*_j_ and the double-exponential kernel

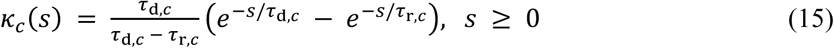

whose peak is close to *w* when *τ*_r,*c*_ ≪ *τ*_d,*c*_. The excitatory conductance was the AMPA channel and the inhibitory conductance the sum of the three GABA channels. Connectivity followed Pfeffer et al. [17] (pyramidal → all; PV → pyramidal, PV; SST → pyramidal, PV and weakly VIP; VIP → SST); synaptic rise/decay times were 0.4/2 ms (AMPA), 0.5/8 ms (PV), 1/20 ms (SST, dendritic) and 0.5/10 ms (VIP), and per-neuron delays were 0.6–2.4 ms. Background input was AMPA Poisson input at rate *λ_p_*, modulated by a shared slow process,

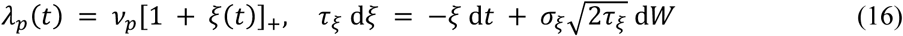

where *ν_p_* is the mean rate for population *p*, [·]_+_ keeps the rate non-negative and *ξ* is an Ornstein–Uhlenbeck process (*W*, a Wiener process) with s.d. *σ_ξ_* = 0.15 and time constant *τ_ξ_* = 80 ms. ChR2 was expressed in 80% of target cells, with lognormal expression levels *e_i_* (mean 1; s.d. 0.5 in log units), and driven by a raised-cosine ramp,

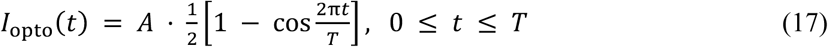

with *T* = 1 s and amplitude *A* at 0.4, 0.7 and 1.0 of the maximum. The primary LFP proxy [30] was a weighted sum of the synaptic currents onto pyramidal cells,

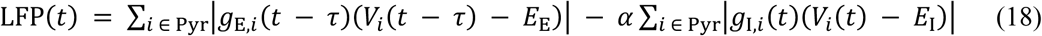

with *τ* = 6 ms and *α* = 1.65; alternatives were summed |currents|, GABA only, AMPA only and the primary proxy plus 2–20% unsorted spiking power. Firing changes were computed per neuron, as for the data, as

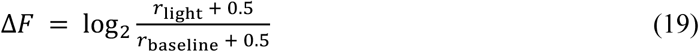

where *r*_baseline_ and *r*_light_ are the rates in the baseline and light windows. Background drive was tuned to spontaneous rates (pyramidal 5, PV 11, SST 5, VIP 10 Hz) and light amplitude to the light-evoked rates of optotagged units (PV 22, SST 48, VIP 46 Hz) by bisection; no spectral quantity was tuned. Six independently wired networks were each simulated with 20 trials per condition (wild type and three lines at three intensities) and measured with the same windows, Welch parameters and fitting methods as the data; confidence intervals are across network instances. Robustness was assessed with 16 variants in which every weight was rescaled (lognormal, σ = 0.3) and inhibitory decay times were redrawn, each re-tuned and re-calibrated. Three post hoc tests targeted the PV failure under the same tuning rules: a soma–dendrite dipole proxy in which perisomatic PV currents entered with the opposite sign to dendritic AMPA and SST currents (four networks, 20 trials); pyramidal-to-pyramidal weights scaled 8- or 20-fold, which made the network unstable; and pyramidal-to-pyramidal weights scaled 4- to 6-fold with the pyramidal–PV and pyramidal–SST loops scaled 2- to 2.5-fold (recurrent share of excitatory drive 18–40%), each re-tuned and re-calibrated (two networks, 12 trials). For this revision both models were re-run from their packages: all Model A outputs and all Model B summary outputs reproduced to rounding (maximum absolute difference 3 × 10⁻⁵), and a second Model B instance was re-tuned and re-calibrated from scratch.

### Natural cell-type state: stimulus omissions

#### Neuropixels (preregistered)

The plan, a model-forecast addendum and a joint-calibration addendum were frozen with SHA-256 hashes and UTC time stamps before omission data were read. The cohort comprised the 54 replication mice (103 sessions; wild type 20, SST 23, VIP 11). Responses in 0.25–0.75 s after omitted flashes were compared with matched ordinary gray windows. Firing changes were per-unit log₂((ω + 0.5)/(g + 0.5)) contrasts; H4 was an intersection–union test of SST and wild-type regular-spiking decreases (VIP descriptive because few mice had tagged VIP units). LFP spectra were parameterized with the settings of this study; H1 tested 30–150 Hz flattening, H2 a larger flattening over 60–150 than 20–60 Hz, and H3 a slope with sequence length. Inference used 9,999 whole-mouse bootstrap draws with Holm correction across H1–H4. A three-probe technical pilot preceded the final code lock and is disclosed. Spectral-shape and summed-rate analyses were exploratory, and their outputs were hash-locked.

#### Two-photon (exploratory)

We used the Allen Brain Observatory Visual Behavior two-photon data [32]: 107 mice (Vip 28, Sst 24, Slc17a7 55) and 326 fields of view in layer 2/3 to upper layer 4. Inferred events and ΔF/F were integrated over 0.25–0.75 s after omitted flashes and after ordinary flashes of the same image and repetition; session time and behavioral state (licking, running, pupil) were regressed out. Class contrasts were estimated with mixed-effects models and 999 whole-mouse bootstrap refits, with Benjamini–Hochberg correction within the family.

### Robustness analyses

All robustness analyses were exploratory and used the saved extractions. *Wild-type light response:* light-minus-baseline Δχ (bleed-cleaned, fixed 30–150 Hz), band power and unit firing (untagged units; visual cortex, LP, LGd, CA1 and DG) in wild-type mice at each intensity, with sign-flip tests across mice and the per-mouse slope over intensity. *Censored regression:* ordinary least squares in log–log space over 30–150 Hz with 65–115 Hz and line-noise bands excluded [34]. *Time-resolved fits:* raw spectrograms (0.2-s windows every 50 ms) averaged over visual-cortex channels, interpolated onto a common 5-Hz grid and fitted at each time point with specparam (fixed 30–150 Hz, up to four peaks of width 10–40 Hz, and a knee model over 10–150 Hz); changes are relative to the pre-light mean (t < −0.1 s). *Reliability:* odd/even channel split halves within each probe (an upper bound because neighbouring channels are correlated) and, in the replication cohort, ICC(2,1) and Spearman correlation of mouse Δχ across the familiar- and novel-image sessions, with Cre − wild-type effects estimated separately for each day; a hierarchical bootstrap resampled mice and then sessions within mice. *Equivalence:* two one-sided tests at ±0.05 and ±0.08 using 90% whole-mouse bootstrap intervals; we also report the smallest bound at which equivalence would be declared. Exact permutation floors for the label-permutation tests are below 10⁻⁶ for every contrast; reported permutation p-values are limited by the 10,000–20,000 random permutations used.

### Software and computation

The pipeline was written in Python (NumPy, SciPy, pandas, h5py, remfile, statsmodels, fooof 1.1.1, matplotlib) and run on a local intel-i7 CPU, streaming NWB files from public AWS buckets. It was validated end-to-end on synthetic Allen-format files with planted effects.

## Data availability

Both datasets are public: Allen Visual Coding Neuropixels (AllenSDK, AWS open data) and Allen Visual Behavior Neuropixels (AWS open data; DANDI:000713). The derived per-channel, per-unit and per-probe tables and the preregistration document will be deposited at [DOI] for publication.

## Code availability

The analysis notebooks (discovery pipeline v1.2, replication pipeline vbn1.0), the synthetic-data generators used for validation, and the statistics and figure scripts will be released at [Zenodo DOI]. The measurement-model (Model A) and circuit-model (Model B) packages, including the two Model B steps that regenerate the proxy summary and model spectrogram, the omission analysis code and frozen plans, and the per-session exploratory extractions will be released at the same DOI. The robustness analyses (run_v3_analyses.py, make_fig_v3.py) and their outputs are included.

## Extended Data figures

**Extended Data Fig. 1:**
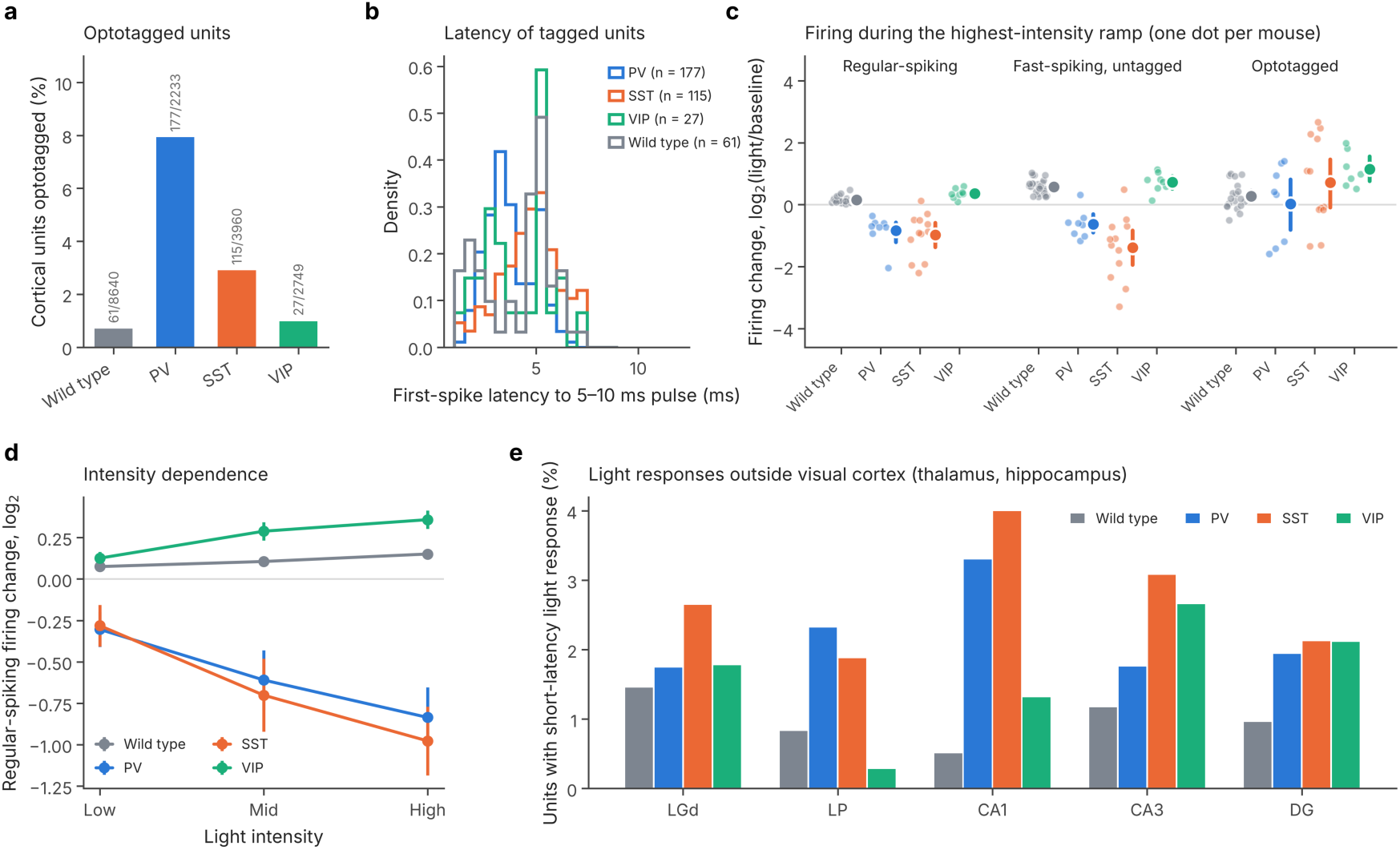
Validation of the optogenetic manipulations (discovery cohort). **a**, Fraction of cortical units optotagged (at least a twofold rate increase, reliability ≥ 0.25 and median latency ≤ 8 ms to 5–10 ms pulses); numbers, tagged/total units. Wild-type ‘tagged’ units (0.7%) estimate the false-positive rate. **b**, First-spike latency of tagged units. **c**, Firing change during the highest-intensity ramp (light window versus baseline), one dot per mouse, for all regular-spiking units, untagged fast-spiking units and tagged units; large dot and bar, mean and bootstrap 95% CI. Regular-spiking change relative to wild type: PV −0.99, SST −1.13, VIP +0.21 log₂ units. **d**, Regular-spiking firing change by light intensity (mean ± s.e.m. across mice). **e**, Units with short-latency light responses in thalamus and hippocampus by genotype; values above wild type indicate light reaching deep structures in Cre mice.

**Extended Data Fig. 2:**
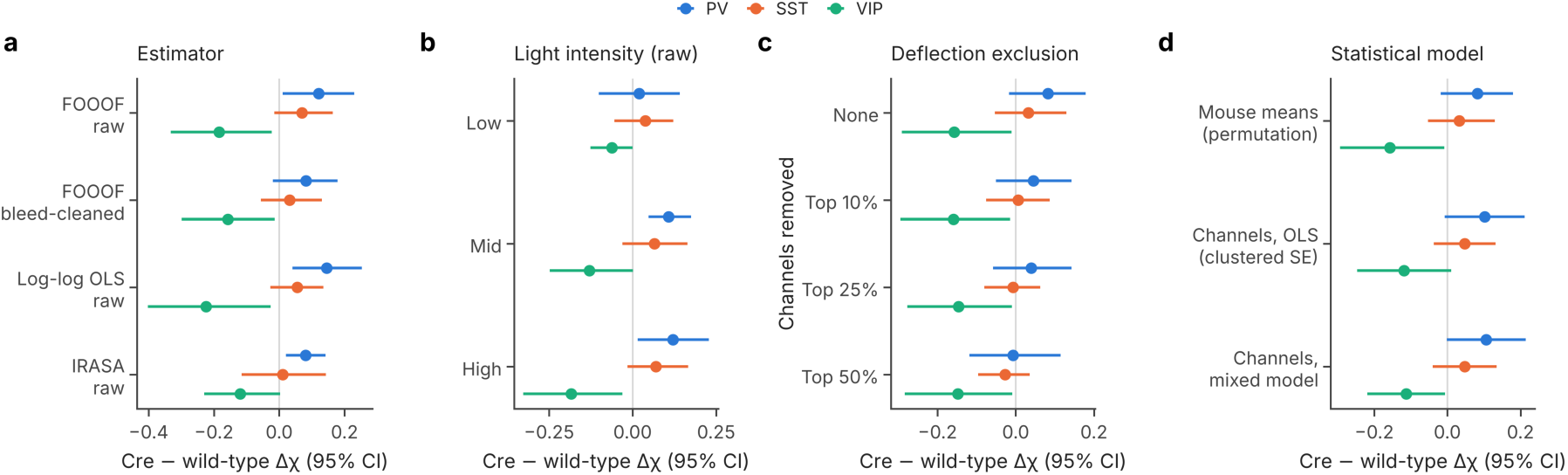
Robustness of the discovery effects. Cre-minus-wild-type Δχ (30–150 Hz, cortex) with 95% bootstrap CIs; PV blue, SST orange, VIP green. **a**, Estimators: FOOOF on raw and bleed-cleaned LFP, log–log regression and IRASA (raw). **b**, Light intensity (raw FOOOF; bleed removal was run at the highest intensity only). **c**, Excluding the cortical channels with the largest light-evoked deflections. **d**, Statistical models: permutation test on mouse means (primary), channel-level regression with mouse-clustered standard errors, and a linear mixed model with a random intercept per mouse (bleed-cleaned; depth bin, area and light source as covariates). The VIP effect has the same sign in every analysis; its interval narrowly includes zero for IRASA (−0.12 [−0.23, +0.003]) and for the clustered channel-level regression (−0.12 [−0.25, +0.01]).

**Extended Data Fig. 3:**
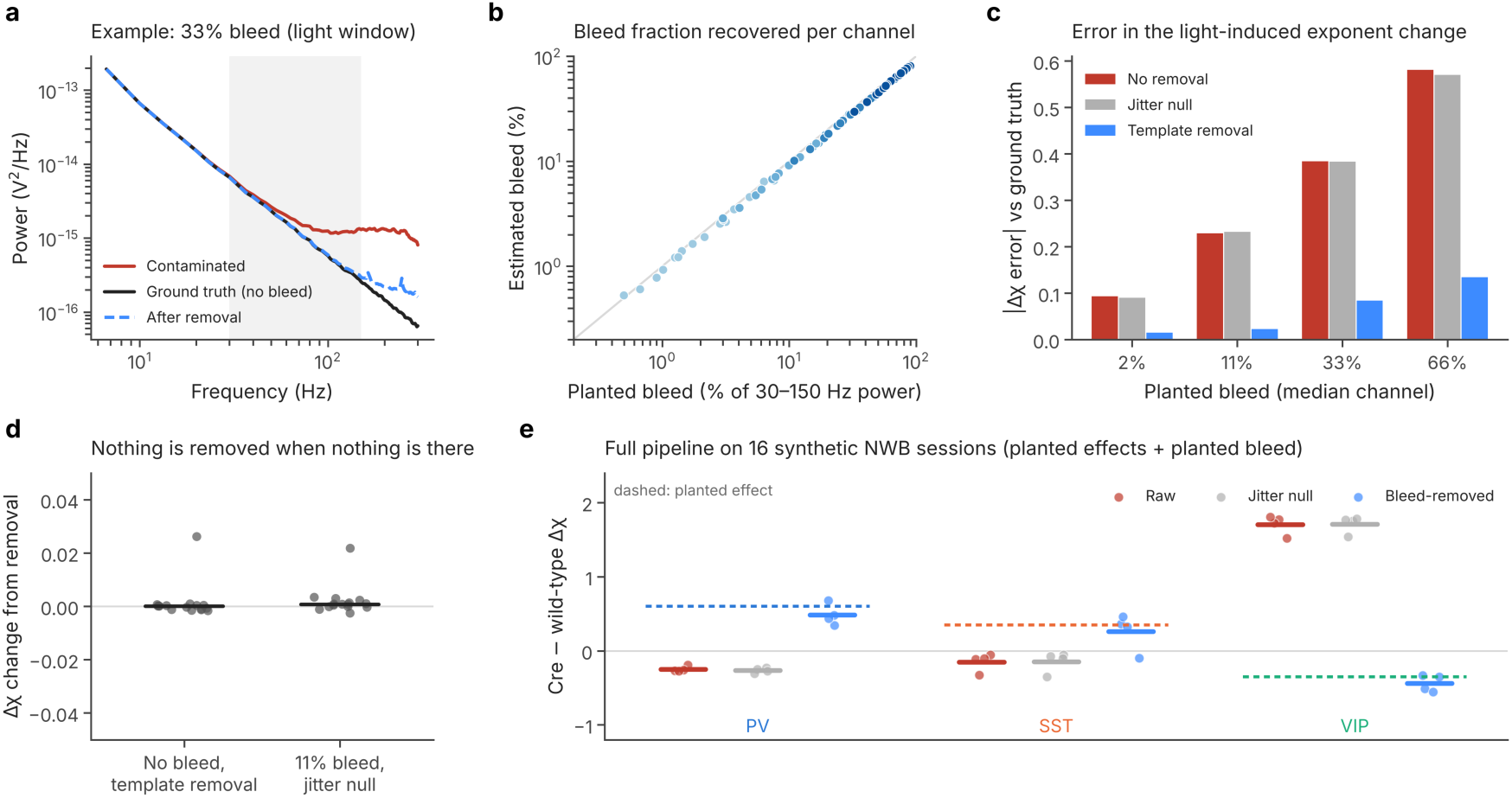
Validation of spike-bleed removal on synthetic data. **a–d**, Ground-truth simulation using the pipeline’s own template-removal code: 16 channels (20 µm apart) of 1/f² background with biphasic spike waveforms from 12 units added at four strengths (median 2–66% of 30–150 Hz power); units fire faster during the light ramp. **a**, Example light-window spectra at 33% bleed. **b**, Estimated versus planted bleed fraction per channel. **c**, Mean absolute error in Δχ relative to the uncontaminated ground truth without removal, with the jittered-spike null and after template removal; removal took out 95–97% of the planted power. **d**, Change in Δχ produced by the procedure when no bleed was present, and when spike times were jittered by 20–100 ms (11% bleed). **e**, The complete pipeline on 16 synthetic NWB sessions with planted genotype effects (dashed; the SST effect was weighted towards superficial channels) and planted bleed: Cre-minus-wild-type Δχ per session for raw, jitter-null and bleed-removed estimates; lines, means.

**Extended Data Fig. 4:**
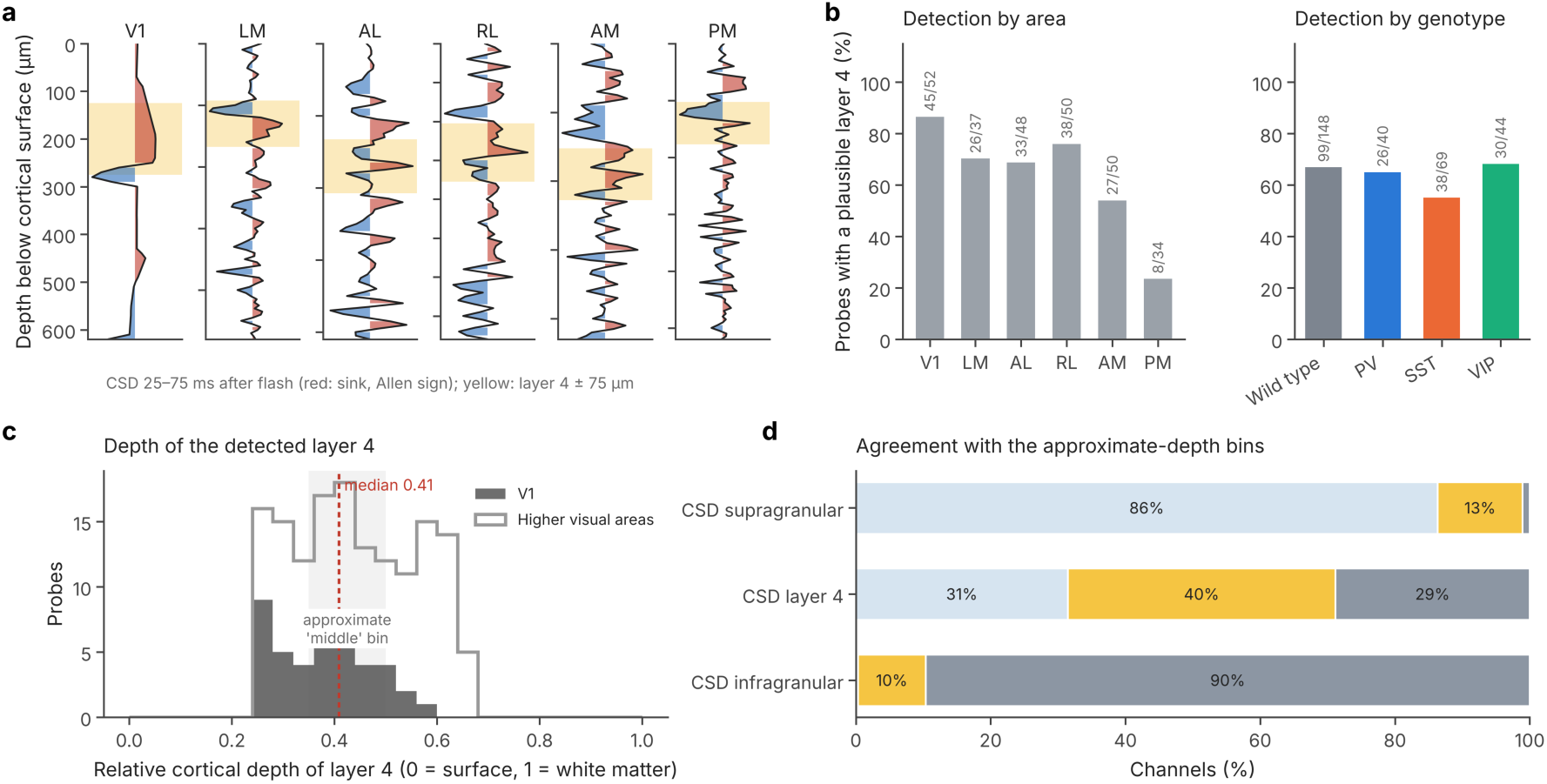
Layer 4 from the flash-evoked current-source density (discovery cohort). **a**, Example CSD profiles (25–75 ms after flash onset, unsmoothed, normalized), one probe per area, with the detected layer 4 ± 75 µm (yellow). Profiles in higher visual areas are noisier than in V1. **b**, Probes with a plausible layer 4 (extremum at relative depth 0.25–0.65) by area and genotype: 193 of 301 overall and 45 of 52 in V1. **c**, Relative depth of the detected layer 4 (median 0.41); grey band, the ‘middle’ approximate-depth bin; the search window limits the distribution to 0.25–0.65. **d**, Percentage of channels in each CSD-defined layer falling in each approximate-depth bin: supra- and infragranular assignments agree with depth for 86% and 90% of channels, but only 40% of CSD layer 4 channels fall in the middle bin.

**Extended Data Fig. 5:**
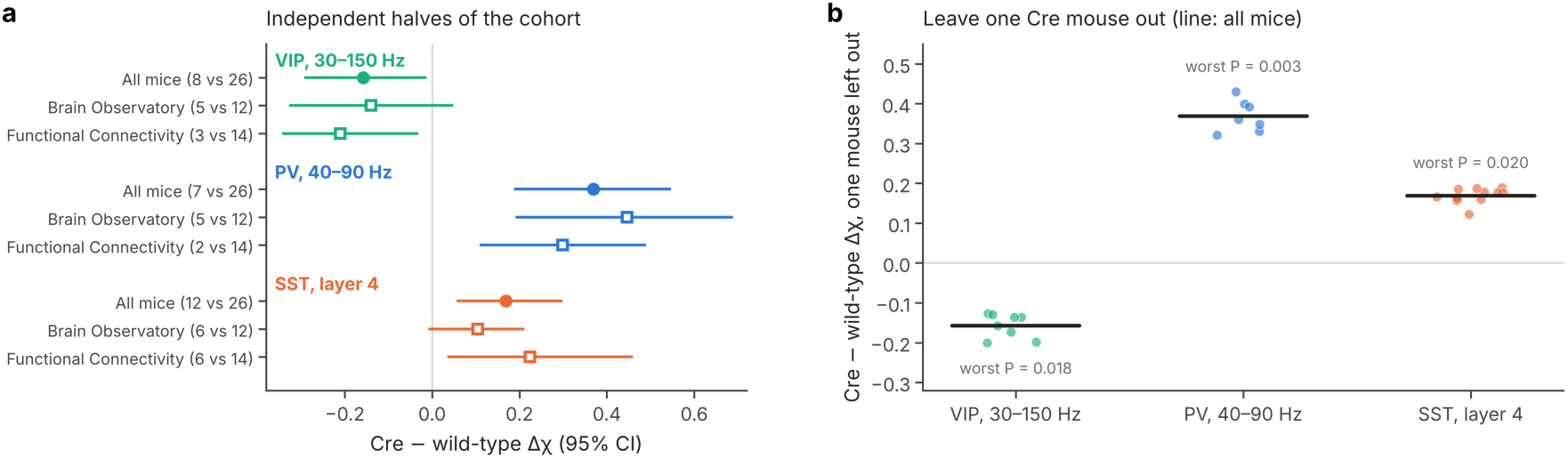
Internal replication in the discovery cohort. **a**, Key effects in all mice (filled) and separately in the Brain Observatory and Functional Connectivity mice (open), which are independent animals; bars, 95% bootstrap CIs; numbers, Cre versus wild-type mice. **b**, Effects recomputed with each Cre mouse left out in turn; line, all mice; worst P, the largest permutation P across drops.

**Extended Data Fig. 6:**
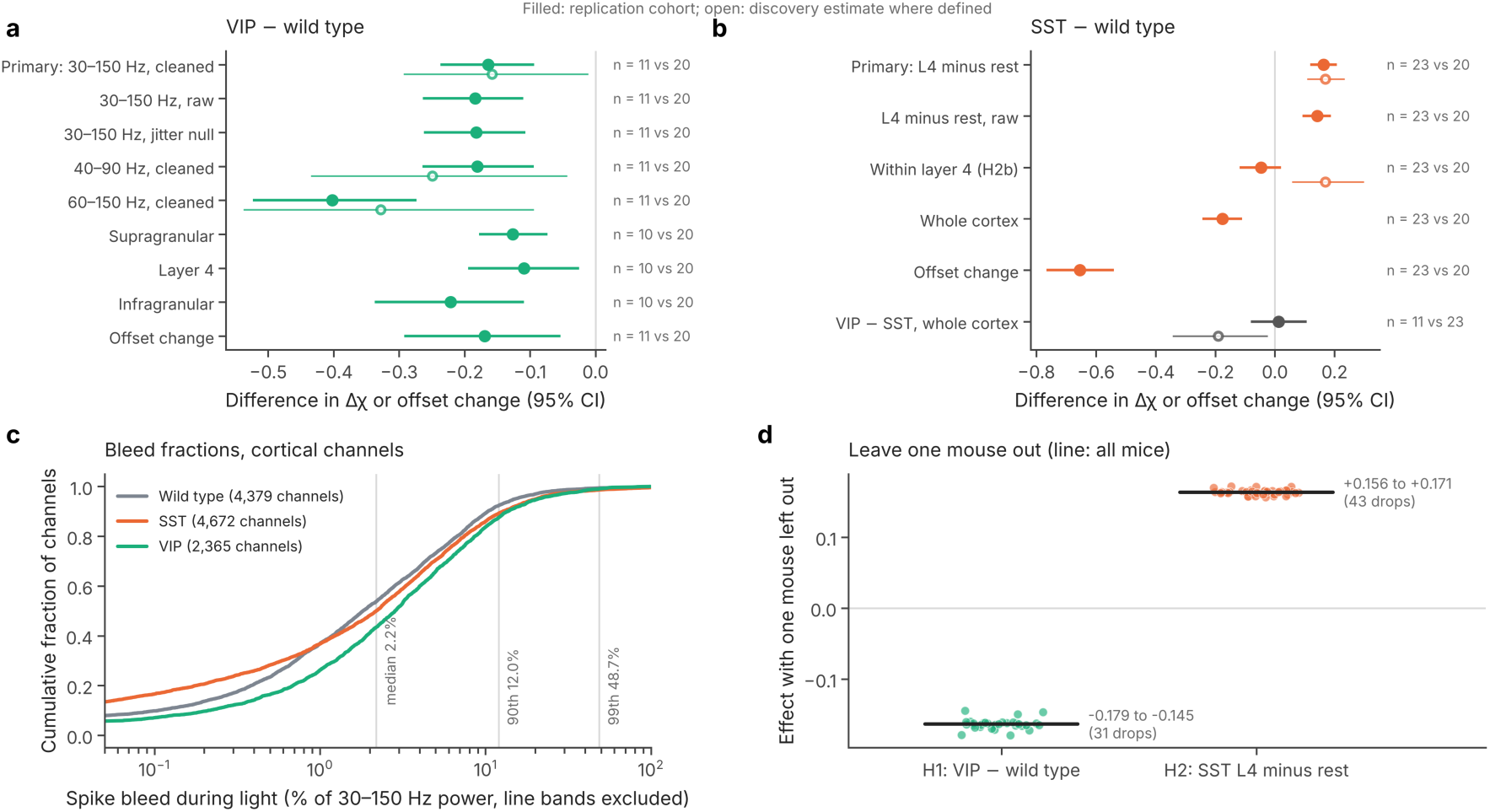
Secondary analyses in the replication cohort. **a**, VIP-minus-wild-type differences for the primary outcome, raw and jitter-null estimates, other bands, CSD layers and the aperiodic offset; open symbols, discovery estimates where defined. **b**, SST-minus-wild-type differences: the primary layer 4 minus other-layers contrast replicates with and without bleed removal, but the within-layer-4 contrast (H2b) does not, and SST activation flattens the exponent across cortex as a whole; VIP minus SST is the pre-specified fallback contrast. **c**, Cumulative distribution of spike-bleed fractions during light in cortical channels (line-noise bands excluded): median 2.2%, 90th percentile 12%, 99th percentile 49%. **d**, H1 and H2 with each mouse (Cre and wild type) left out in turn; line, all mice. Bars, 95% bootstrap CIs.

**Extended Data Fig. 7:**
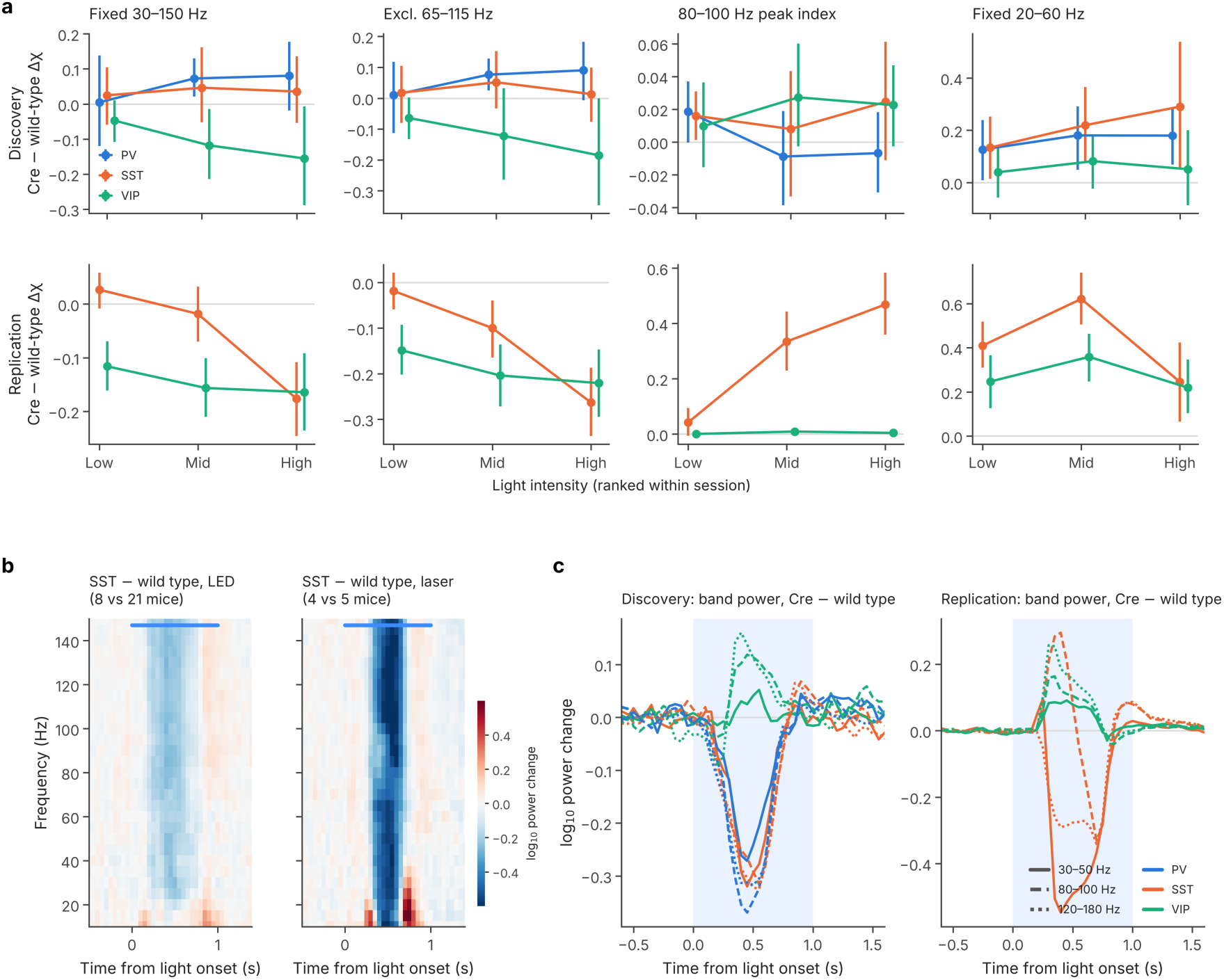
intensity-resolved effects, discovery-cohort spectrograms and band time courses. **a**, Cre-minus-wild-type Δχ by light intensity (ranked within session) for fixed 30–150 Hz and peak-excluding fits, the 80–100 Hz peak index and fixed 20–60 Hz fits, in the discovery (top) and replication (bottom) cohorts (mouse means, 95% bootstrap CIs). Knee-model and peak-aware fits were run at the highest intensity only (Fig. 6d). **b**, SST-minus-wild-type change in power over time in the discovery cohort, separately for LED and laser sessions; blue line, light ramp. No narrowband peak rises above wild type; laser sessions show a stronger broadband suppression. **c**, Time course of 30–50, 80–100 and 120–180 Hz power, Cre minus wild type, in each cohort (log₁₀ change from the pre-light period, mouse means); shaded, light ramp.

**Extended Data Fig. 8:**
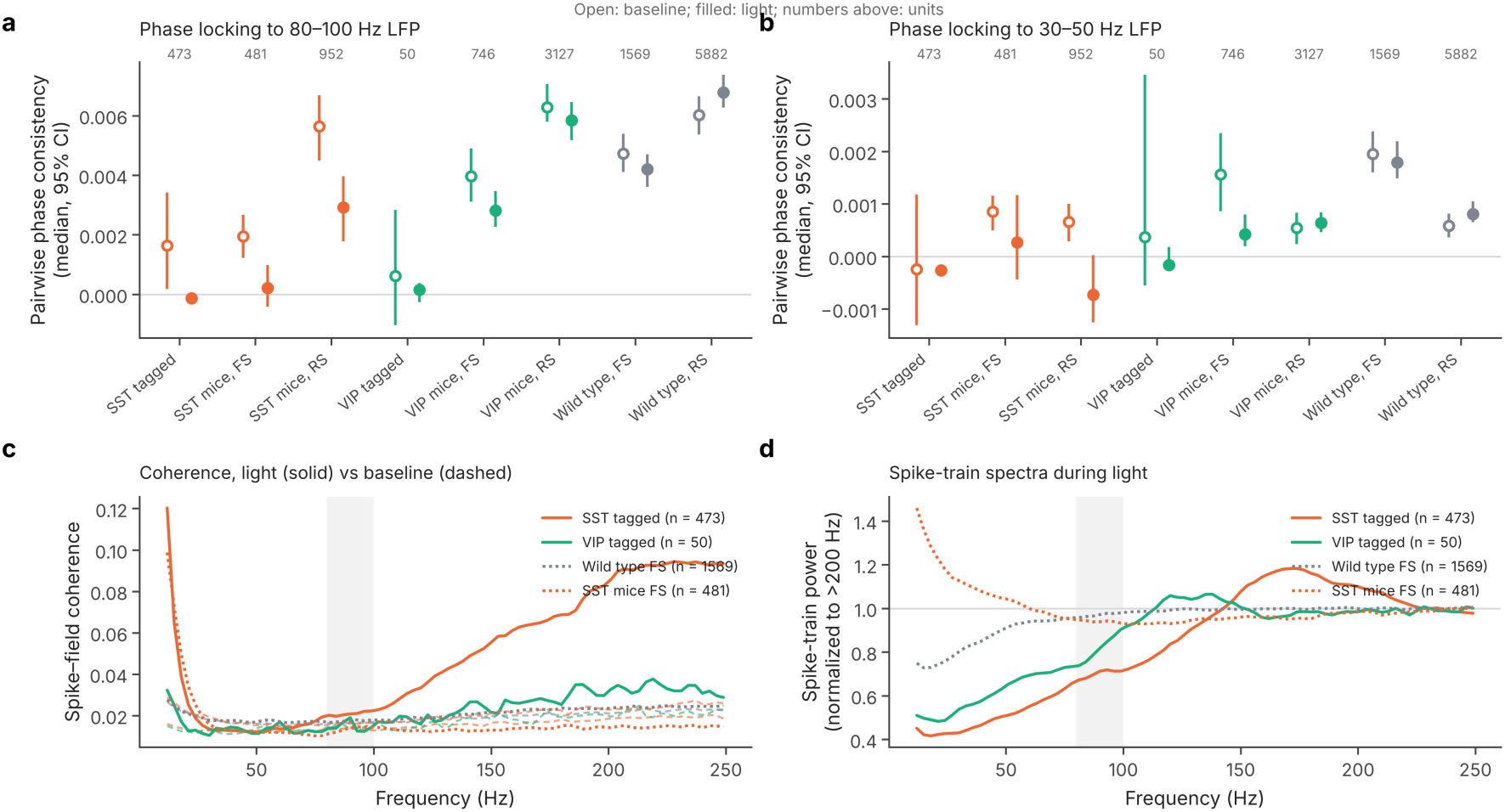
spike–LFP coupling by unit class (replication cohort). **a,b**, Pairwise phase consistency with 80–100 Hz (a) and 30–50 Hz (b) LFP on each unit’s recording channel, at baseline (open) and during light (filled), highest intensity, cortex; median and bootstrap 95% CI; units with at least 50 spikes in the light window and 20 at baseline. Tagged SST units show no locking to 80–100 Hz during light (median −0.0001; n = 473). **c**, Spike–field coherence during light (solid) and baseline (dashed). For tagged SST units the increase grows steadily with frequency instead of peaking at 80–100 Hz, as expected if each unit’s own spike waveform contributes on its recording channel. **d**, Spike-train spectra during light, normalized to power above 200 Hz; tagged SST units show no 80–100 Hz peak.

**Extended Data Fig. 9:**
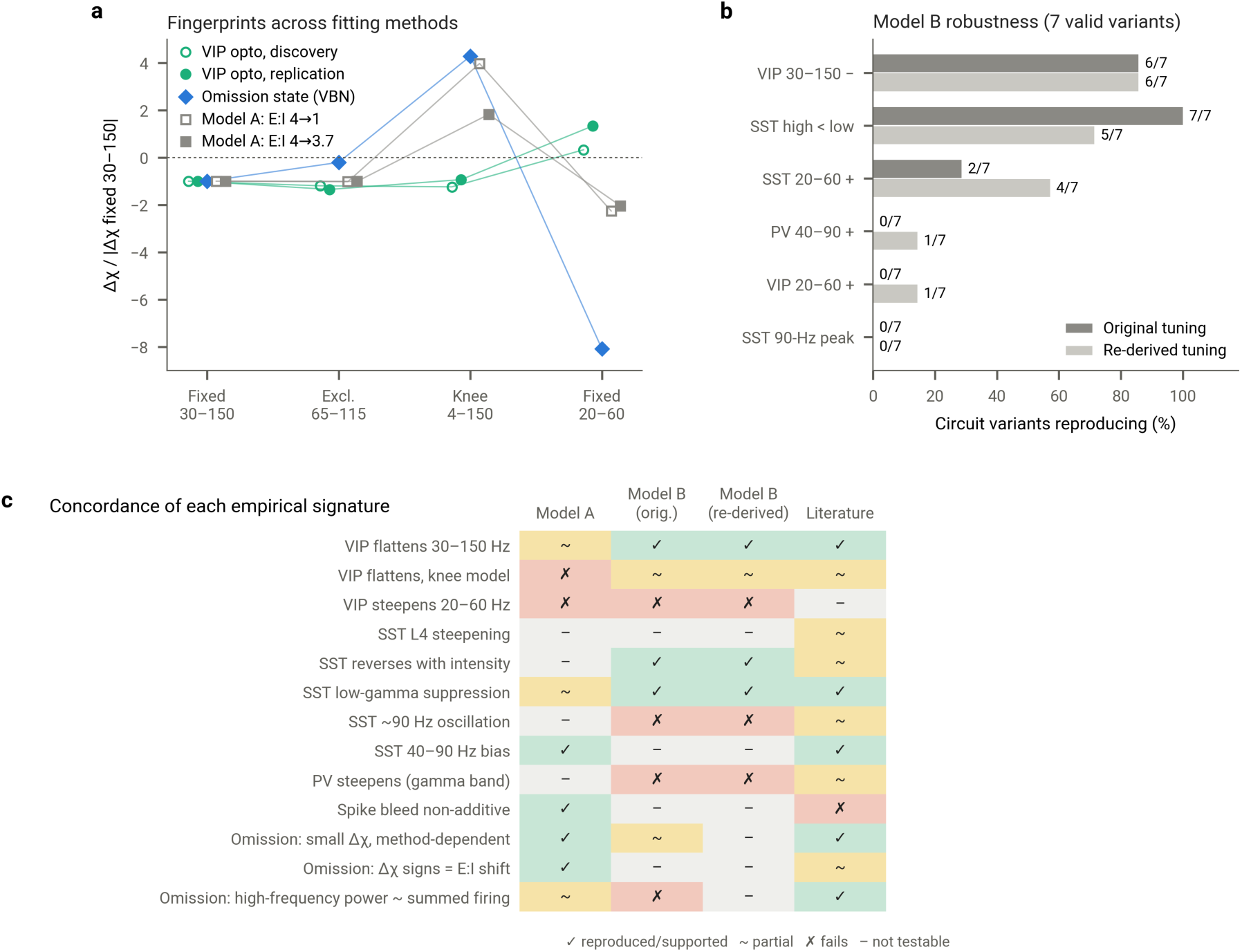
Model–data concordance after re-running both models. **a**, Fingerprints across fitting methods, normalized to the fixed 30–150 Hz change: VIP optogenetic (discovery, replication), omission state, and measurement-model E:I shifts (ratio 4 → 1 and 4 → 3.7). **b**, Fraction of seven valid circuit variants reproducing each signature with the original and an independently re-derived tuning. **c**, Concordance of every empirical signature with the measurement model, both circuit-model instances and published evidence [36,37,40,42,43,45,46].

**Extended Data Fig. 10:**
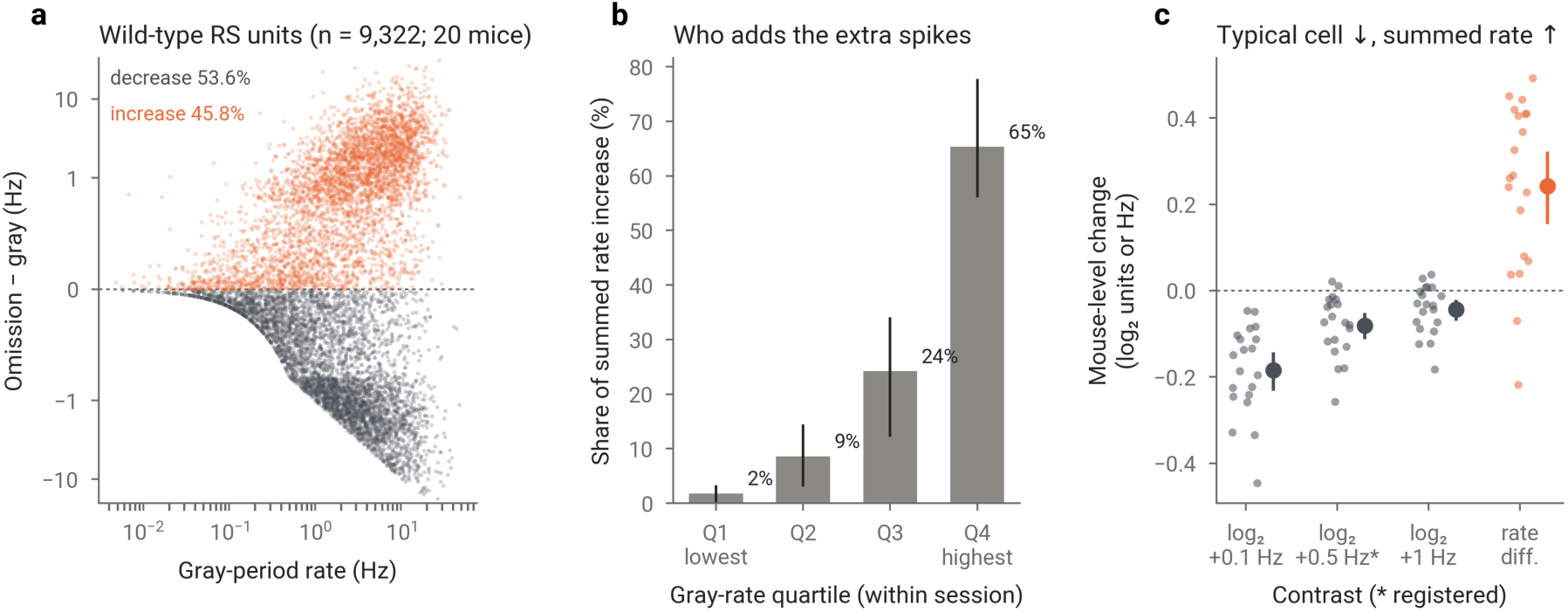
During omissions the typical excitatory neuron fires less, but summed excitatory firing increases. **a**, Wild-type regular-spiking units (n = 9,322; 20 mice): gray-period rate versus omission-minus-gray change (symmetric-log axis). **b**, Share of the summed rate increase contributed by each within-session quartile of gray rate (95% mouse-bootstrap CI). **c**, Per-mouse change as an offset log₂ ratio (offset 0.1, 0.5 [registered] or 1 Hz) or as an arithmetic rate difference. Exploratory except the registered offset.

**Extended Data Fig. 11:**
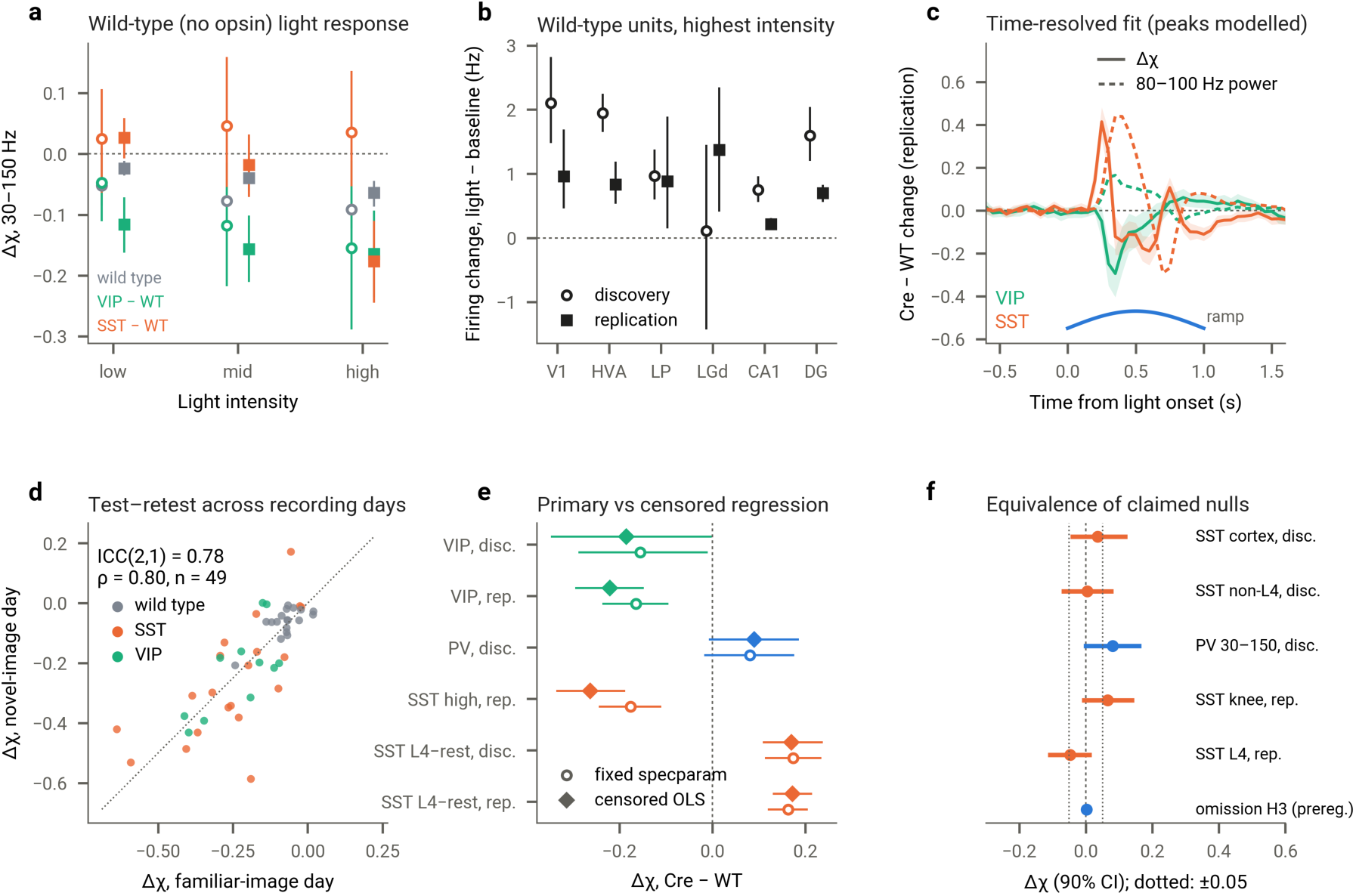
Robustness of the optogenetic effects. **a**, Light-minus-baseline Δχ (bleed-cleaned, 30–150 Hz) in wild-type mice (no opsin; gray) and Cre − wild-type contrasts for VIP (green) and SST (orange) at each intensity; open, discovery; filled, replication; 95% whole-mouse bootstrap CIs. **b**, Firing change of untagged wild-type units at the highest intensity by region. **c**, Time-resolved Cre − wild-type change in the exponent (solid; peaks modelled) and in 80–100 Hz power (dashed) across the light ramp (blue), replication. **d**, Mouse-level Δχ on the two recording days (familiar and novel images); gray, wild type; green, VIP; orange, SST. **e**, Main effects estimated with fixed specparam (open) and censored regression excluding 65–115 Hz (filled). **f**, 90% intervals of claimed nulls against an equivalence bound of ±0.05 (dotted). All analyses exploratory.

**Extended Data Fig. 12:**
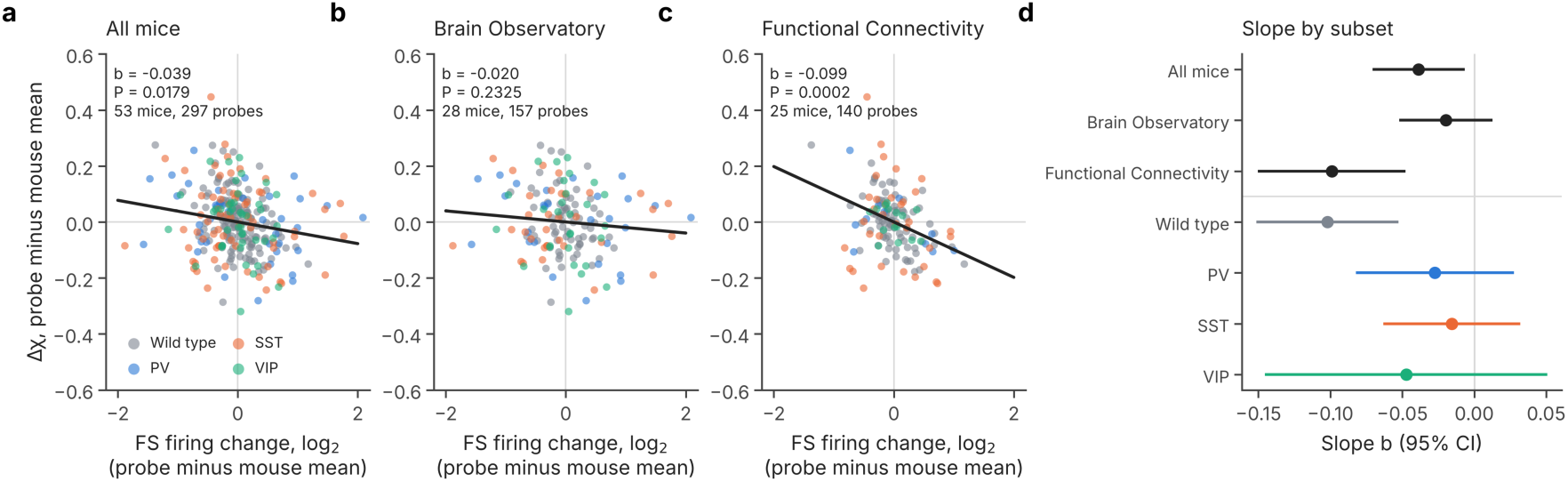
Within-mouse relation between fast-spiking firing and the exponent. **a–c**, Probe-level change in the bleed-cleaned exponent against change in fast-spiking firing, both relative to the mouse mean, in all mice and in the two independent halves of the cohort; line, regression slope with mouse-clustered standard errors. **d**, Slopes (95% CI) by subset. The negative relation (more fast-spiking firing, flatter spectrum) is significant overall (b = −0.039, P = 0.018) but is carried by the Functional Connectivity mice (−0.099, P = 0.0002; Brain Observatory −0.020, P = 0.23) and by wild-type mice (−0.102); no Cre line shows it on its own.

**Extended Data Fig. 13:**
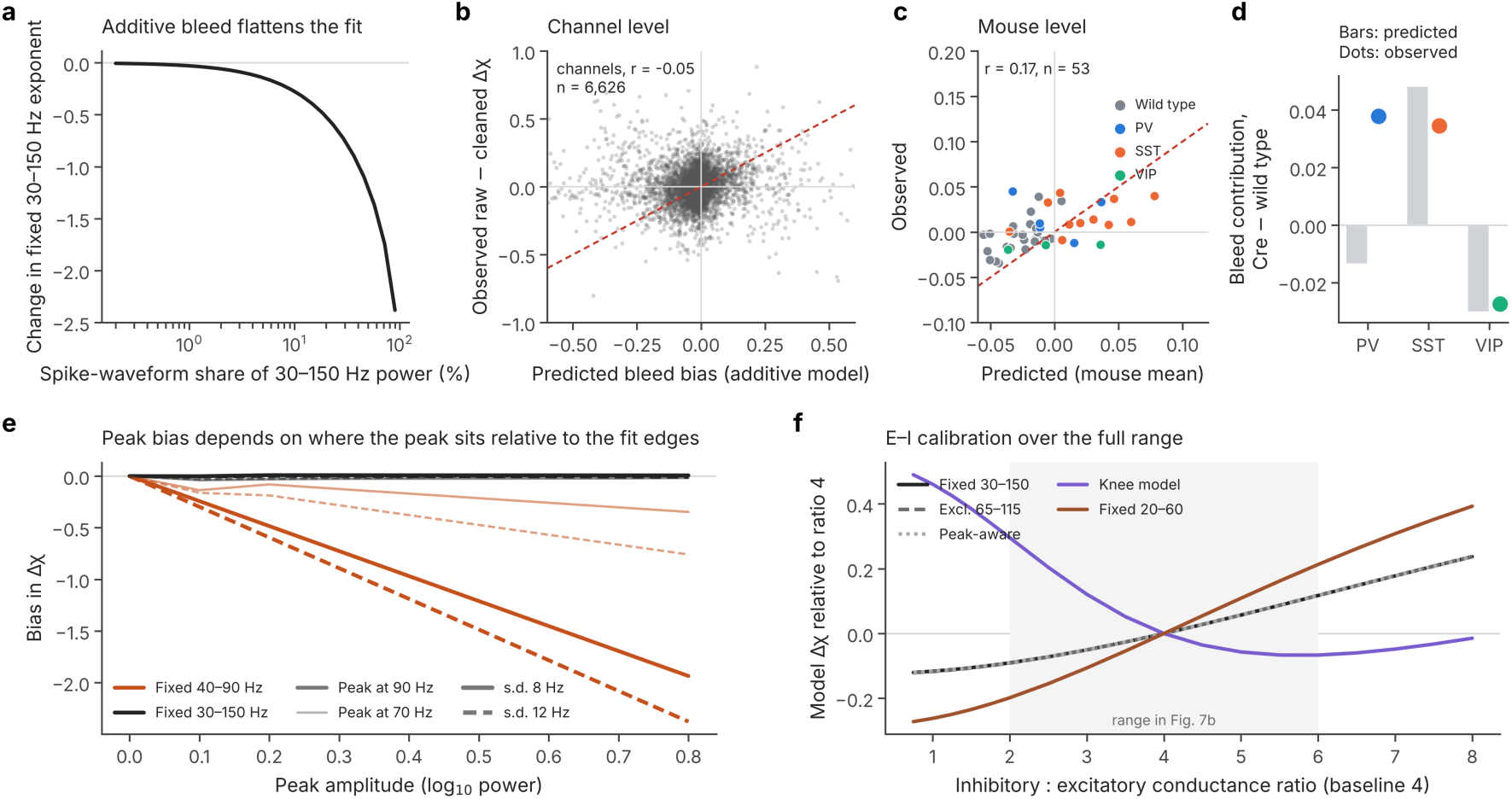
Measurement model: spike bleed, peak position and the full E–I calibration. **a**, Change in the fixed 30–150 Hz exponent as spike-waveform power is added to the model spectrum. **b–d**, Bleed bias predicted by this additive model from each channel’s measured bleed fractions, against the observed raw-minus-cleaned shift in Δχ (discovery cohort), for channels (b, r = −0.05), mice (c, r = 0.17) and genotype contrasts relative to wild type (d). The additive model reproduces the VIP contrast and approximates the SST contrast but has the wrong sign for PV. **e**, Bias produced by a narrowband peak at 90 or 70 Hz with standard deviation 8 or 12 Hz, for fixed fits over 40–90 Hz and 30–150 Hz. **f**, Model Δχ across conductance ratios from 0.75 to 8 for five fitting methods; shaded, the range shown in Fig. 7b.

